# A pre-existing CS- population implements new learning during extinction to preserve learned value

**DOI:** 10.64898/2026.12.14.772898

**Authors:** Ee-Lynn Yap, Marlon Blanquart, Daniel J. Choi, L. F. Abbott, Richard Axel

## Abstract

In adaptive behaviors, previously acquired knowledge must be updated when circumstances change, yet should not be unlearned because it may become relevant again. Extinction provides a classic example: omission of reinforcement following a conditioned stimulus (CS+) leads to diminished conditioned responses, but these responses can be rapidly reacquired. Long-standing theories posit that extinction reflects new learning that competes with, rather than erases, the original association. However, the neural implementation of this adaptive process remains elusive. Here we show that a functionally enigmatic population of neurons encoding stimuli that are not reinforced (CS-) implements new learning during extinction while preserving learned value. During classical appetitive conditioning, mice discriminate a set of odors that predict reward from another set that are unrewarded. With initial discrimination learning, the CS- population emerges in the medial prefrontal cortex (mPFC), distinct from the well-established population encoding reinforced CS+ cues. Using neural activity-based genetic tagging, optogenetics, and high-density electrophysiology, we show that these populations are functionally opposing: whereas the CS+ population drives reward-seeking, the CS- population suppresses reward-seeking and negatively regulates the CS+ population. During extinction, previously rewarded CS+ cues recruit the pre-existing CS- population, engaging this opposing circuit to suppress reward-seeking without overwriting prior learning. Upon reacquisition of conditioned behavior, the CS- population is disengaged while the original CS+ representation is rapidly reactivated. Extending the classic Rescorla-Wagner model of associative learning to incorporate a second, opposing representation recapitulates savings during reacquisition. These findings provide a circuit mechanism through which reinforcement learning can be stable while behavioral output remains flexible.

## Introduction

The regulation of biological processes, from individual molecules to neural circuits, consistently engages mechanisms of activation and repression. The evolution of both modes of control enhances flexibility and adaptability and affords the opportunity for the cell or the organism to respond appropriately to multiple changing contingencies. A switch from activation to repression reveals an inherent adaptability, since the active state can often be restored in response to subsequent environmental changes. This flexibility has been described in exquisite detail in the control of gene expression but is also apparent in the control of behavior.

Adaptive behaviors are often the consequence of learning. Acquired knowledge must be updated when contingencies change, but the original learning must be stably maintained because prior contingencies may reoccur. Pavlov (1927)^1^ identified this problem in early studies of associative learning, where he described behavioral extinction. The repeated presentation of a conditioned stimulus (CS+) in the absence of reinforcement progressively diminished the conditioned response, yet the response could spontaneously recover with time. Pavlov proposed that extinction did not erase the memory of the CS+, but instead reflected a second learning event, in which an inhibitory process suppresses the behavior elicited by the CS+. Later behavioral observations showed that extinguished responses can renew with changes in context, be reinstated following re-exposure to the unconditioned stimulus (US), or be rapidly reacquired upon restoration of reward, providing further evidence that the original CS-US association persists after extinction^2,3^. These observations gave rise to the prevailing view that extinction establishes a new inhibitory association that coexists with the original association^2,4–7^. Considerable progress has been made in elucidating the neural mechanisms underlying extinction^3,8–12^. However, nearly a century after Pavlov’s original observations, the neural implementation of this new learning and how it suppresses conditioned behavior while preserving the original association remains unresolved.

Prior work on associative learning has shown that mice learn to discriminate odors that predict water reward (CS+) from odors that are unrewarded (CS-)^13–15^. The identity of these odors is represented in the primary olfactory (piriform) cortex^16,17^. Piriform projects to ventrolateral orbitofrontal cortex (OFC)^18,19^, generating a representation of rewarded CS+ odors during learning^13,20^. However, this representation of value in the OFC is transient and diminishes after learning despite the persistence of conditioned behavior. During learning, a stable representation of CS+ cues is established in the medial prefrontal cortex (mPFC)^14,21–30^ that contributes to persistent behavioral responses to olfactory stimuli^13^ (see also^14,15,31,32^).

Importantly, unrewarded odors elicit a distinct CS- representation in the mPFC. Thus, discrimination learning generates a representation of CS+ odors in the mPFC that drives licking and a CS- representation whose function was unknown. This CS- representation may have evolved to both suppress licking and facilitate extinction. These observations have led us to propose a model of extinction learning in which the CS- population affords an organism the ability to adapt while preserving previously learned value. In this model, CS+ cues that no longer predict reward now activate the pre-existing CS- circuit established during initial discrimination learning (**Fig. 1a**). Engagement of this CS- population negatively regulates the CS+ ensemble, thereby suppressing reward-seeking. During reacquisition, the CS- representation is suppressed allowing the original CS+ representation to be reactivated. Our model provides a neural implementation of the inhibitory process first proposed by Pavlov nearly a century ago, allowing extinction to suppress the expression of a previously learned association without erasing it.

**Fig. 1.**
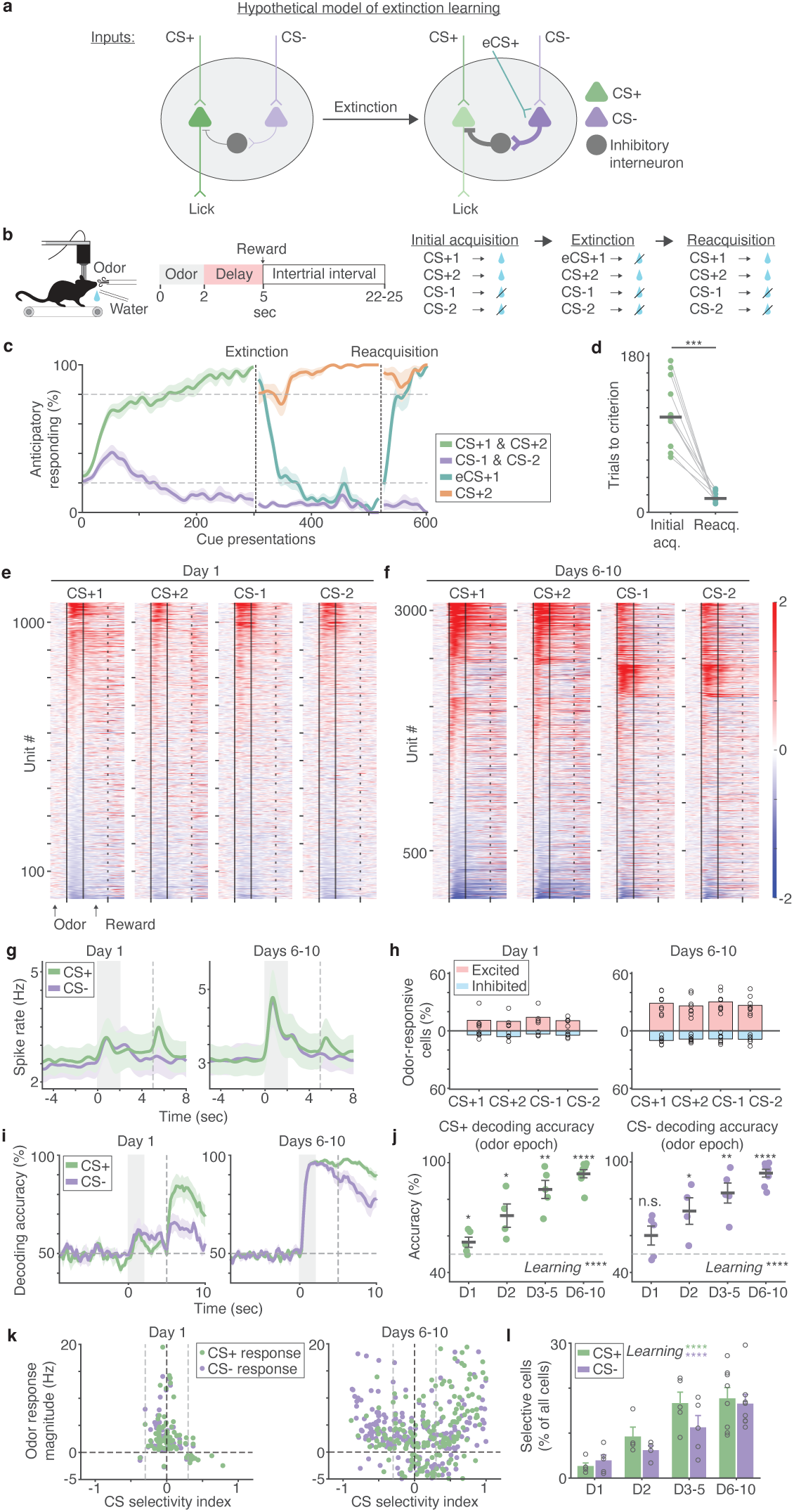
Emergence of persistent representations of rewarded CS+ and unrewarded CS- stimuli with learning. **a**, Proposed model in which extinction of a previously rewarded CS+ (extinguished or eCS+) recruits the CS- population. Recruitment of the CS- population suppresses CS+ population activity and reward-seeking behavior without erasing the original CS+-reward association. **b,** Olfactory-based appetitive trace conditioning task, extinction, and reacquisition paradigm. Mice discriminated two rewarded odors (CS+1, CS+2) from two unrewarded odors (CS-1, CS-2). Odors were presented for 2 s, followed by a 3-s trace period and water delivery on CS+ trials; trials were randomly interleaved with a 17-20-s intertrial interval (∼80 trials per session). During extinction, reward was omitted from CS+1 (eCS+1) but maintained for CS+2, and subsequently restored during reacquisition. **c,** Anticipatory responding across training (mean ± s.e.m., N = 32 mice). **d,** Odor presentations to criterion during initial acquisition and reacquisition for paired mice (N = 11 mice); lines connect the same mouse; bars indicate median. Two-sided Wilcoxon signed-rank test, p = 9.8 × 10^-4^. **e,f,** Trial-averaged, z-scored activity of mPFC neurons on Day 1 (left, N = 5 sessions / 5 mice, n = 1,071 cells) and Days 6–10 (right, N = 13 sessions / 8 mice, n = 3,080 cells). Neurons were sequentially sorted by decreasing odor response to CS+1, CS+2, CS-1 and CS-2 among cells exceeding z > 1. Gray lines indicate odor presentation; reward occurred 3 s after odor offset. **g,** Population responses to CS+ (green) and CS- (purple) odors on Day 1 and Days 6-10. Lines and shading, mean ± s.e.m. across mice. Gray shading, odor presentation; dashed line, reward delivery. **h,** Percentage of neurons significantly excited (pink) or inhibited (blue) by each conditioned odor on Day 1 and Days 6-10 (p < 0.01, Wilcoxon rank-sum test of odor epoch, 0 to 2 sec, versus baseline epoch, -2 to 0 sec). Points represent mice; bars, mean. **i,** SVM decoding of CS+ (green) and CS- (purple) trials from mPFC population activity on Day 1 and Days 6-10 (liblinear, leave-one-out cross-validation). Lines and shading, mean ± s.e.m. across mice; horizontal dashed line, chance (50%). **j,** CS+ (left) and CS- (right) decoding accuracy during the odor epoch across learning. Points represent mice; lines and error bars, mean ± s.e.m. One-sided one-sample t-tests versus 50% chance (from left to right, CS+: p = 0.039, 0.023, 0.001, 8.8 × 10^-8^; CS-: p = 0.061, 0.024, 0.002, 7.4 × 10^-8^). Learning-related increases in decoding accuracy were assessed using one-sided linear mixed-effects trend tests with learning stage as a continuous fixed effect and mouse identity as a random intercept, with Benjamini-Hochberg FDR correction across the six CS+/CS- decoder-by-epoch tests (odor epoch CS+: p = 1.1 × 10^-11^; CS-: p = 1.6 × 10^-9^; see **Extended Data Fig. 1** for delay and reward epoch results). **k,** CS-selectivity index versus odor-response magnitude for individual neurons of a representative mouse each on Day 1 and Days 6-10. Selectivity was defined by an auROC-based CS-selectivity index (|index| ≥ 0.3) among neurons significantly modulated by at least one conditioned odor (p < 0.01, absolute baseline-subtracted odor response ≥ 0.5 Hz). Green, CS+ responses; purple, CS- responses. Dashed vertical lines, CS-selectivity threshold (|index| = 0.3). **l,** Percentage of CS+ (green) and CS- (purple) selective neurons across learning. Points represent mice; bars, mean ± s.e.m.

## Emergence of persistent representations of rewarded CS+ and unrewarded CS- stimuli with learning

We performed high-density Neuropixels recordings^33–35^ in the mPFC as mice learned an appetitive classical conditioning task. Mice learned to discriminate two odors (CS+1 and CS+2) that predicted water reward from two odors (CS-1 and CS-2) that were unrewarded (**Fig. 1b**). After learning this task (**Fig. 1c**, median, 6.1 days to criterion; interquartile range, 4.3-6.9 days; N = 26 mice), reward was omitted from CS+1 trials (extinguished or eCS+1), while the second CS+ odor (CS+2) remained rewarded (**Fig. 1b**). During this extinction phase, anticipatory licking to eCS+1 cues progressively declined, reaching extinction criterion (≤20% anticipatory responding) after 30.0 ± 3.1 eCS+1 presentations (mean ± s.e.m.; range: 10-58 eCS+1 trials, N = 17 mice). Upon restoration of reward (reacquisition phase), the conditioned response to CS+1 was reacquired approximately sevenfold faster than during initial learning (**Fig. 1d, Extended Data Fig. 1a**, median 109.2 compared with 16 CS+1 presentations, N = 11 mice, p = 0.00098, two-sided Wilcoxon signed-rank test). Although recent studies suggest that extinction can result in degradation of the original cue-reward association when rewards continue to be delivered independently of the extinguished cue^36,37^, the rapid reacquisition we observe despite continued reinforcement of CS+2 is consistent with the preservation of the original association.

We examined neural representations in the mPFC during each phase of the task. We recorded spiking activity from layer 2/3 of prelimbic mPFC using an acute Neuropixels 1.0 or 2.0 configuration, sampling different populations of neurons across training. In total, we isolated 6,237 units over ten days of the initial discrimination learning phase (N = 29 sessions; 16 mice). On day 1, mPFC neurons responded to all odors non-specifically (**Fig. 1e**). As learning progressed, we observed the emergence of two distinct populations of neurons, one responsive to rewarded CS+ odors, and a second responsive to unrewarded CS- odors (**Fig. 1f, Extended Data Fig. 1b**). These responses were time-locked to odor onset, with activity declining over the subsequent trace period (**Fig. 1g, Extended Data Fig. 1c**). After learning, 27.5 ± 3.6% of neurons exhibited excitatory responses to the CS+ odors (range 14.7-41.9%), and 28.5 ± 3.3% to the CS- odors (range 17.0-44.9%). A smaller proportion exhibited odor-evoked suppression (CS+: 9.4 ± 1.1%, range: 3.7–13.6%; CS-: 8.6 ± 1.4%, range: 2.7-15.0%; mean ± s.e.m., N = 8 mice; **Fig. 1h, Extended Data Fig. 1d**). A substantial proportion of neurons excited by one CS+ odor also responded to the other CS+ odor (81.7 ± 2.7%, range 66.7-92.3%), with similarly high overlap between responses to the two CS- odors (78.6 ± 2.1%, range 70.0-88.0%; **Extended Data Fig. 1e**). The high degree of overlap between CS+1- and CS+2-responsive neurons, and similarly between CS-1- and CS-2-responsive neurons, suggests that these neurons may encode learned value. In contrast, 40.5 ± 4.9% of odor-responsive neurons exhibited excitatory responses to both CS+ and CS- odors.

Decoding using a support vector machine (SVM) revealed a progressive increase in the ability to distinguish rewarded from unrewarded odors with 93.9 ± 2.1% accuracy after learning (range 82.1-99.5%, **Fig. 1i,j, Extended Data Fig. 1f,g**). In contrast, odor identity could be decoded, albeit with far less accuracy (CS+: 68.0 ± 3.8%; CS-: 60.6 ± 3.3%, chance 50%; **Extended Data Fig. 1h-k**). We further quantified CS selectivity at the single-neuron level using an auROC-based selectivity index that compared trial-by-trial responses to CS+ and CS- odors. Each neuron’s selectivity can range from -1 to 1, with 0 indicating no selectivity, and - 1 and 1 indicating maximal selectivity for CS- and CS+ cues, respectively. We defined CS selective neurons as those with an absolute selectivity index ≥ 0.3. The auROC analysis confirmed that the CS+ and CS- selective neurons were sparse early in learning but became progressively more prevalent over learning (**Fig. 1k,l**). Analysis of neural activity in error trials demonstrates that the CS+ and CS- responses do not reflect differences in licking behavior (**Extended Data Fig. 1l,m**). Thus, discrimination learning establishes distinct, spatially intermingled CS+ and CS- representations in the mPFC.

## Functional role of the CS- population in negatively regulating reward-seeking behavior

Our model proposes that the CS+ population that emerges with learning should elicit licking upon activation, whereas activation of the CS- population should suppress licking. We therefore tested the functional role of the two populations using a genetic strategy involving the activity-dependent transcription factor Fos. We employed a genetic knock-in mouse line, FosTRAP2^38–41^ (herein ‘TRAP2’), in which a tamoxifen-inducible Cre recombinase is placed under the control of the endogenous Fos locus (**Fig. 2a**). In these animals, delivery of 4-hydroxytamoxifen (4-OHT) after exposure to odors would create a temporary window during which the expression of Cre-dependent reporter or effector genes can be permanently induced. This would allow the specific expression of channelrhodopsin-2 (ChR2)^42^ or halorhodopsin (eNpHR3.0) in CS+ or CS- neurons.

**Fig. 2.**
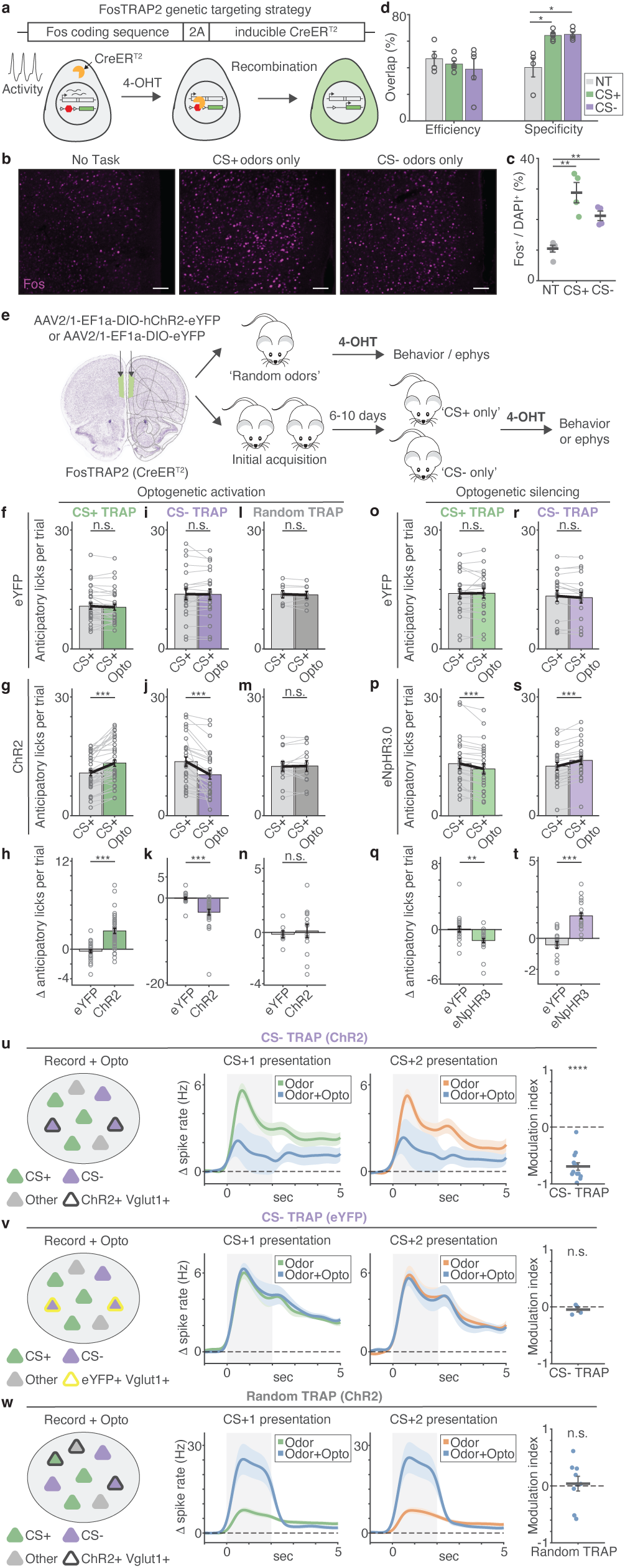
Functional role of CS- population in negatively regulating reward-seeking behavior. **a**, Neural activity-based genetic strategy to access CS+ or CS- population (FosTRAP2, i.e., TRAP2). Fos coding sequence is followed by a self-cleaving peptide (2A) and a 4-hydroxytamoxifen (4-OHT) inducible CreER. When a cell is active, CreER is made but remains in the cytoplasm. Introduction of 4-OHT induces a conformational change that allows CreER to enter the nucleus, causing recombination to occur and expression of an effector gene. This cell is thus considered ’TRAPed’. **b,** Representative Fos immunostaining in the mPFC (prelimbic cortex, PrL) following No Task (NT), CS+, or CS- presentation. Animals were trained on the initial discrimination task for 6-10 days. Upon 2-3 days of stable performance, mice were exposed to either CS+ or CS- trials exclusively for one session, and subsequently harvested for Fos immunostaining. A third group of animals were head-fixed for 6-10 days with no task exposure as controls. Scale bar: 100 μm. **c,** Percentage of DAPI+ cells expressing Fos in the mPFC. Points indicate individual mice; mean ± s.e.m.. Two-sample t-tests with Holm correction for three pairwise comparisons: NT vs CS+, p = 0.0021; NT vs CS-, p = 0.0021; CS+ vs CS-, p = 0.0847 (NT, N = 5 mice; CS+, N = 4 mice; CS-, N = 4 mice). **d,** Validation of TRAP2 crossed to a mouse line containing Cre-dependent H2B (nuclear protein) fused to mCherry reporter. Efficiency is defined as the percentage of Fos+ cells that were TRAPed. Specificity is defined as the percentage of TRAPed cells that were Fos+ following re-exposure to the same conditions (NT, N = 4 mice; CS+, N = 6 mice; CS-, N = 5 mice). Points indicate individual mice; mean ± s.e.m.. Wilcoxon rank-sum tests with Holm correction separately within each measure: Specificity, CS+ vs No Task, p = 0.0286; CS- vs No Task, p = 0.0317; CS+ vs CS-, p = 0.931. **e,** Experimental strategy for activity-dependent expression of effector gene (ChR2 or eNpHR3.0) or control eYFP in mPFC neurons activated by CS+, CS-, or random odor presentation. Mice underwent behavioral testing or electrophysiology starting 3 weeks after 4-OHT administration (see Methods). **f,g,i,j,l,m,** Effect of optogenetic activation of CS+ (**f,g**), CS- (**i,j**), or randomly (**l,m**) TRAPed populations on anticipatory licking during CS+ odor presentation. In the RandomTRAP cohort, odor-responsive neurons were TRAPed in naïve mice by presenting two odors of neutral valence distinct from those used in the subsequent discrimination task. Mice were then trained on the discrimination task prior to optogenetic manipulation. Mean anticipatory licks per trial are shown for interleaved No Opto and Opto CS+1 and CS+2 trials in eYFP control and ChR2-expressing mice. Points indicate individual mice; lines connect paired measurements; bars indicate mean ± s.e.m.. **h,k,n,** Optogenetic effect on anticipatory licking, quantified as the within-mouse difference between Opto and No Opto trials (Δ anticipatory licks per trial) for eYFP and ChR2 mice. Points indicate individual mice; bars indicate mean ± s.e.m.. Paired two-tailed t-tests were used to compare No Opto and Opto trials within each group (**f,g,i,j,l,m**); two-sample Welch’s t-tests were used to compare the optogenetic effect (Δ anticipatory licks per trial) between eYFP and ChR2 mice (**h,k,n**). CS+ TRAP: eYFP, N = 31, p = 0.19; ChR2, N = 40, p = 1.7 × 10^-8^; Δ eYFP vs ChR2, p = 5.0 × 10^-9^. CS- TRAP: eYFP, N = 21, p = 0.86; ChR2, N = 27, p = 5.3 × 10^-5^; Δ eYFP vs ChR2, p = 9.8 × 10^-5^. Random TRAP: eYFP, N = 8, p = 0.61; ChR2, N = 13, p = 0.82; Δ eYFP vs ChR2, p = 0.66. **o-t,** Similar to **f-n** but with optogenetic silencing (eNpHR3.0). CS+ TRAP: eYFP, N = 21, p = 0.86; eNpHR3.0, N = 24, p = 3.0 × 10^-5^; Δ eYFP vs eNpHR3.0, p = 2.7 × 10^-3^. CS- TRAP: eYFP, N = 19, p = 0.065; eNpHR3.0, N = 22, p = 1.2 × 10^-7^; Δ eYFP vs eNpHR3.0, p = 1.0 × 10^-7^. **u,** Left, Schematic of simultaneous high-density electrophysiological recordings and optogenetic stimulation in CS- TRAP (ChR2) mice. Filled symbols indicate CS+, CS-, and other cells; outlined symbols indicate optotagged Vglut1+ neurons. All analyses of odor-evoked responses were restricted to non-optotagged neurons. Middle, Population peristimulus time histograms (PSTHs) show responses of CS+ neurons to CS+1 and CS+2 odors presented without or with optogenetic stimulation of CS- TRAPed neurons. Lines indicate mean and shading indicates s.e.m.; gray shading indicates the odor presentation period. Right, Optogenetic modulation index of CS+ responses, calculated for each non-optotagged CS+ neuron as the difference in odor-evoked responses with optogenetic stimulation minus without optogenetic stimulation, divided by the sum of their absolute values. Modulation indices were averaged across neurons within each recording session and then across sessions within each animal (N = 13 mice; one-sample t-test versus 0, p = 1.1 × 10^-7^). Negative values indicate suppression. **v,** Same as **u** but for CS- TRAP mice expressing eYFP rather than ChR2 (N = 4 mice; p = 0.31). **w,** Same as **u** but following optogenetic stimulation of a randomly TRAPed population expressing ChR2 (N = 9 mice; p = 0.77).

We first demonstrated that CS+ and CS- odors induce Fos expression in 28.8 ± 3.3% and 21.2 ± 1.5% of mPFC neurons, respectively (**Fig. 2b,c, Extended Data Fig. 2a-f**). We then used a Cre-dependent H2B-mCherry reporter to confirm efficient and selective labeling of Fos-expressing neurons in the TRAP2 line. We found that ∼40% of Fos+ cells expressed mCherry (CS+: 42.9 ± 2.3%; CS-: 39.0 ± 8.0%), and ∼65% of mCherry+ cells expressed Fos (CS+: 64.4 ± 1.4%; CS-: 65.2 ± 1.9%; mean ± s.e.m.; **Fig. 2d, Extended Data Fig. 2g**). Further, using fluorescence in situ hybridization, we found that the majority of TRAPed cells expressed *Vglut1* transcripts and were therefore excitatory neurons (**Extended Data Fig. 2h,i**).

Having validated the TRAP2 strategy, we employed viral vectors to introduce Cre-dependent ChR2 into the mPFC to manipulate either the CS+ or CS- population (**Fig. 2e, Extended Data Fig. 3a-c**). We found that optogenetic activation of the CS+ population when paired with CS+ odors increased the number of anticipatory licks per trial (**Fig. 2f-h**). In contrast, optogenetic activation when paired with CS- odors did not elicit an increase in anticipatory licking (**Extended Data Fig. 3d,e**). Moreover, optogenetic activation of the CS+ population in the absence of odor and reward also elicited an increase in licking, suggesting that activation of the CS+ population alone is sufficient to generate licking (**Extended Data Fig. 3f,g**). Light-evoked enhancement of licking was not observed under any condition in control animals expressing Cre-dependent eYFP (**Fig. 2f-h, Extended Data Fig. 3d-g**). The observation that the pairing of optogenetic activation of the CS+ cells with exposure to CS- odors fails to elicit an increase in anticipatory licking suggests that odor-evoked activation of the CS- population may exert an inhibitory effect over the CS+ population. In accord with this suggestion, optogenetic activation of the CS- population during CS+ odor presentation decreased the number of anticipatory licks per trial (**Fig. 2i-k, Extended Data Fig. 3d,e**).

In control experiments, we TRAPed a random population of odor-responsive cells in the mPFC of naive mice using two odors distinct from the four odors used in the discrimination task (**Fig. 2e**, RandomTRAP). We then trained these mice on the discrimination task and found that optogenetic activation of these neurons did not alter the average number of anticipatory licks in response to CS+ or CS- odors (**Fig. 2l-n, Extended Data Fig. 3d,e**). This experiment demonstrates that the behavioral effects observed upon optogenetic activation of either CS+ or CS- cells are specific and not a general consequence of activating random odor-responsive mPFC neurons.

In contrast to optogenetic activation, we found that optogenetic silencing of the CS+ population with halorhodopsin led to a modest albeit significant decrease in anticipatory licking, whereas silencing of the CS- ensemble increased licking in response to CS+ odors (**Fig. 2o-t, Extended Data Fig. 3h,i**). Taken together, these results reveal that the CS+ and CS- ensembles serve opposing behavioral roles.

## The CS- population negatively regulates CS+ population activity

The observation that activation of the CS+ and CS- populations elicits opposing behaviors is in accord with our proposed model. Despite their opposing effects on behavior, the two populations exhibit broadly similar patterns of long-range connectivity (**Extended Data Fig. 4**). This raises the possibility that the regulation of reward-seeking behavior might be a consequence of local interactions within the mPFC. Our model predicts that the suppression of licking to CS+ odors we observed upon activation of the CS- population results from CS- mediated inhibition of the CS+ population (**Fig. 1a**). We examined this element of the model by combining activity-dependent tagging with Neuropixels recordings in the mPFC (**Fig. 2e**). We introduced a Cre- and Flp-dependent ChR2-eYFP into the mPFC of Vglut1-Flp;TRAP2 mice. This dual-recombinase strategy ensures that ChR2 is expressed selectively in active excitatory neurons. We identified neurons directly activated by light (ChR2+ or optotagged neurons) by examining spiking responses to brief light pulses (**Extended Data Fig. 5a-d**). We then examined the effects of activating the TRAPed population on the odor responses of neurons that were not directly light-responsive.

After learning, optogenetic activation of the TRAPed CS- population strongly suppressed responses of the CS+ population to CS+ odors (**Fig. 2u**). We quantified this suppression by calculating a modulation index for each neuron that normalizes for differences in absolute response magnitude. Optogenetic activation of the CS- population resulted in inhibition of CS+ responses across animals (modulation index = -0.693 ± 0.066, mean ± s.e.m.; **Fig. 2u, Extended Data Fig. 5e**). In contrast, no significant modulation was observed in control animals expressing eYFP instead of ChR2 in the TRAPed CS- population (−0.050 ± 0.041; **Fig. 2v**). In an additional control experiment, we TRAPed a random population of odor-responsive cells in the mPFC of naive mice and then trained mice on the discrimination task. Optogenetic activation of this randomly TRAPed population did not significantly modulate CS+ responses (0.039 ± 0.129, **Fig. 2w**), indicating that activation of an arbitrary odor-responsive mPFC population does not produce the suppression observed following CS- population activation.

The suppression of CS+ responses by the CS- population raised the question of whether this inhibition is reciprocal. Optogenetic activation of the TRAPed CS+ population did not significantly alter CS- responses (0.197 ± 0.200, **Extended Data Fig. 5f-o**). Moreover, activation of the TRAPed CS+ population did not significantly suppress responses of other CS+ neurons (−0.109 ± 0.160; **Extended Data Fig. 5g**). These results reveal a directional interaction between the two learned representations, in which the CS- population negatively regulates the CS+ population.

## Engagement of the CS- population provides a neural instantiation of new learning during extinction

The ability of the CS- population to diminish reward-seeking and CS+ responses raises the possibility that it may mediate extinction learning. As our model predicts, during extinction, when a CS+ cue is no longer paired with reward, it activates the CS- population, which in turn inhibits the CS+ population and suppresses anticipatory responding (**Fig. 1a**). This mechanism would allow the memory of the CS+ to be maintained despite the extinction of learned behavior. The memory of the CS+ could result in the rapid reacquisition of reward-seeking when the original cue-outcome contingency is restored^5–7^.

We therefore performed electrophysiological recordings in the mPFC to determine whether a CS+ cue that no longer predicts reward activates the CS- population. After discrimination learning, one CS+ odor (extinguished or eCS+1) was no longer followed by reward, while the second CS+ odor (CS+2) remained rewarded. Mice extinguished anticipatory licking to eCS+1, while maintaining reward-seeking to the remaining CS+2 odor (**Fig. 1b**).

Electrophysiological recordings reveal that whereas relatively few CS- neurons had responded to CS+1 prior to reward omission (19.1 ± 5.0 %, mean ± s.e.m.), by the end of the first extinction session 36.9 ± 7.1% of the pre-existing CS- population responded to the extinguished eCS+1 cue, and this number increased to 84.9 ± 5.2% by the sixth extinction session (**Fig. 3a-e, Extended Data Fig. 6a-d**, linear mixed-effects model, β = 22.02, p = 2.84 × 10^-7^). This transformation was particularly striking at the single-neuron level: a representative CS- neuron progressively acquired robust responses to eCS+1 across extinction trials, coincident with the disappearance of anticipatory licking (**Fig. 3f**). This recruitment of the CS- population was accompanied by a 5.3-fold increase in mean response amplitude by the sixth extinction session (from 0.95 ± 0.37 Hz prior to extinction to 5.05 ± 0.84 Hz; **Fig. 3i,j**, linear mixed-effects model, β = 1.28, p = 1.99 × 10^-6^). Relatively few neurons that were not selective for either CS+ or CS- responded to eCS+1 throughout extinction (**Fig. 3e, Extended Data Fig. 6d**). Thus, the emergence of eCS+1 responses during extinction was largely confined to the pre-existing CS- population, rather than to a newly recruited population of neurons.

**Fig. 3.**
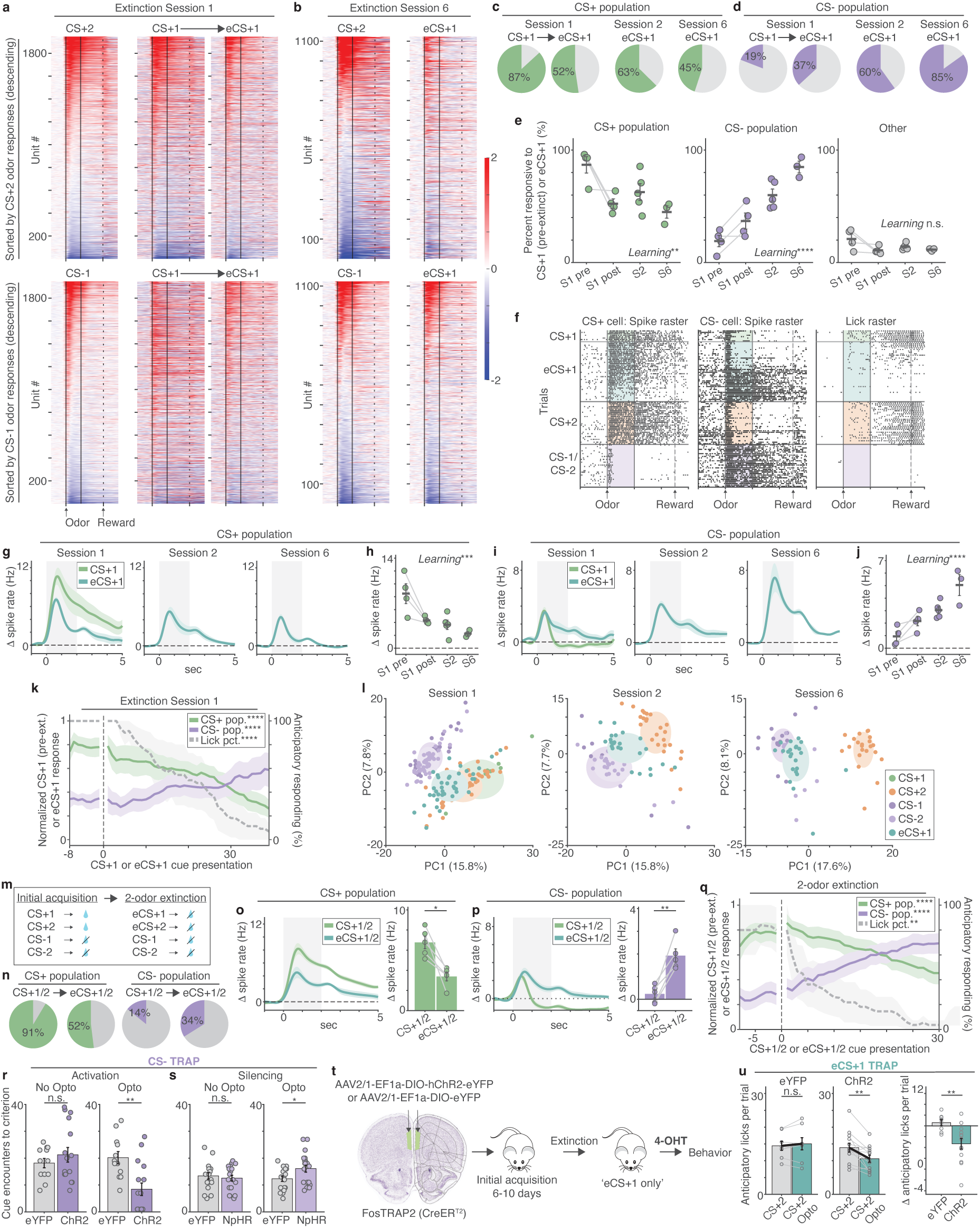
Engagement of CS- population provides a neural instantiation of new learning during extinction. **a**, Trial-averaged, z-scored activity of mPFC neurons during the first session of extinction (N = 4 sessions / 4 mice, n = 1,946 cells). Following initial discrimination learning, mice underwent six extinction sessions over three weeks (two sessions per week). (Top) Neurons were sorted by decreasing odor responses to CS+2. Responses during CS+2 (left), CS+1 (middle) and eCS+1 (right) trials are shown with the same ordering. (Bottom) Same dataset as top but this time neurons were sorted by decreasing odor responses to CS-1. Responses during CS-1 (left), CS+1 (middle) and eCS+1 (right) trials are shown with the same ordering. Gray lines indicate odor presentation; reward occurred 3 s after odor offset on reinforced trials. During the first extinction session, responses to all rewarded CS+1 trials and a window of eight eCS+1 trials late in the session were analyzed. All eCS+1 trials were included in subsequent extinction sessions. Responses to the remaining odors were calculated using all corresponding trials. **b,** Similar to **a** but for the sixth session of extinction (N = 3 sessions / 3 mice, n = 1,123 cells). (Top) Neurons were sorted by decreasing odor responses to CS+2. Responses during CS+2 (left) and eCS+1 (right) trials are shown. (Bottom) Same dataset as top but neurons sorted by decreasing odor responses to CS-1. Responses during CS-1 (left) and eCS+1 (right) trials are shown. **c,** Fraction of CS+ neurons exhibiting significant excitatory responses to rewarded CS+1 or extinguished CS+1 (eCS+1) across extinction sessions 1, 2 and 6. CS+ neurons were identified by preferential responses to rewarded (CS+1 and CS+2 on session 1, CS+2 on sessions 2 and 6) over unrewarded (CS-1 and CS-2) odors, using an auROC-based selectivity index ≥ 0.3, with significant excitatory odor response (p < 0.01, Wilcoxon rank-sum test; odor-evoked firing rate ≥ 0.5 Hz above baseline). Colored sectors indicate the fraction of CS+ neurons significantly excited by CS+1 or eCS+1 (p < 0.01, Wilcoxon rank-sum test; Δ firing rate ≥ 0.5 Hz); gray sectors indicate the remaining neurons. **d,** Similar to **c**, showing fraction of CS- neurons exhibiting significant excitatory responses to CS+1 or eCS+1 across extinction sessions 1, 2, and 6. CS- neurons were identified by preferential responses to unrewarded odors (selectivity index ≤ −0.3), with a significant excitatory response to at least one CS- odor. Fractions are averages across mice (N = 4, 5, and 3 mice for extinction sessions 1, 2, and 6). **e,** Fraction of CS+ (green), CS- (purple), and Other (gray) neurons exhibiting significant excitatory responses to CS+1 or eCS+1 across extinction. Other neurons were defined as neurons that did not meet the criteria for classification as CS+ or CS- neurons. Changes in the fraction of responsive neurons were assessed using linear mixed-effects models with extinction stage (session 1 before reward omission, session 1 after reward omission, session 2 and session 6) as an ordinal fixed effect and mouse identity as a random intercept (CS+, β = -11.37, p = 0.00590; CS-, β = 22.02, p = 2.84 × 10^-7^; Other, β = -2.55, p = 0.0600). **f,** Representative spike rasters from a CS+ neuron (left) and a CS- neuron (middle), with corresponding licking behavior (right) during extinction session 1. Each row represents an individual trial, with vertical ticks indicating action potentials or licks. Trials are grouped by odor identity (CS+1, eCS+1, CS+2, and CS-1/CS-2) and ordered chronologically within each group. Shaded regions indicate the 2-s odor presentation; the dotted vertical line in the lick raster indicates the time of expected reward delivery. Horizontal lines separate trial blocks. All three rasters are aligned to the same trials. **g,** Population PSTHs of CS+ neurons in response to CS+1 (green) and eCS+1 (teal) during extinction sessions 1 (left), 2 (middle) and 6 (right). Responses are expressed as changes in firing rate (Δ spike rate, Hz) relative to the 5-s pre-odor baseline. Lines and shading, mean ± s.e.m. across mice. Gray shading, odor presentation (session 2: N = 5 sessions / 5 mice, n = 2,723 cells; sessions 1 and 6 as above). **h,** Mean baseline-subtracted firing rates (Δ firing rate, Hz) of CS+ neurons in response to CS+1 or eCS+1 across extinction sessions 1, 2 and 6. Changes in response amplitude were assessed using a linear mixed-effects model with extinction stage as an ordinal fixed effect and mouse identity as a random intercept (β = -2.09, p = 1.92 × 10^-4^; N = 4, 5 and 3 mice for sessions 1, 2 and 6, respectively). **i,** Same as **g** but for CS- neurons. **j,** Same as **h** but for CS- neurons (β = 1.28, p = 1.99 × 10^-6^). **k,** Trial-by-trial evolution of CS+ (green) and CS- (purple) population activity and anticipatory responding (gray) during initial extinction. Neural responses were calculated as the mean baseline-subtracted firing rate of CS+ or CS- neurons on each trial, min-max normalized separately for each population within each mouse across rewarded CS+1 trials and subsequent eCS+1 trials, then averaged across mice. Anticipatory responding was defined as the presence of at least one lick during the 1-s period preceding expected reward delivery. Lines and shading, mean ± s.e.m. across mice. Vertical dashed line marks the transition from rewarded CS+1 to unrewarded eCS+1 trials. Mixed-effects models with mouse as a random intercept revealed a significant decrease in CS+ population activity (β = -0.0135, p = 8.17 × 10^-18^), an increase in CS- population activity (β = 0.00755, p = 8.43 × 10^-6^), and a decrease in anticipatory responding (β = -0.1569, p = 4.85 × 10^-9^) across extinction trials. In a multivariable mixed-effects logistic regression model predicting anticipatory responding from CS+ activity, CS- activity, and trial number, CS+ activity was positively associated with responding (β = 3.803, p = 0.00268), whereas CS- activity was not (β = -0.975, p = 0.373); trial number remained significant (β = -0.112, p = 0.000113). N = 4 mice. **l,** Representative principal component analysis (PCA) of odor-evoked population activity during extinction sessions 1, 2, and 6. Each point represents the population response on an individual trial, calculated as the change in firing rate during the 2-s odor period relative to the 5-s pre-odor baseline, standardized for each neuron across trials, and projected onto the first two principal components. Shaded ellipses indicate ±1 SD of the trial-by-trial population responses along each PC for each trial type. Percentages indicate variance explained by each component. **m,** Schematic of two-odor extinction paradigm. Following initial acquisition, both previously rewarded odors (CS+1 and CS+2) were presented without reward (eCS+1 and eCS+2), whereas CS-1 and CS-2 remained unrewarded. **n,** Fraction of CS+ (green) and CS- (purple) neurons exhibiting significant excitatory responses to rewarded CS+1/2 or extinguished eCS+1/2 during two-odor extinction. CS+ and CS- neurons were identified as described above for extinction session 1. Responses to rewarded CS+ odors were calculated using all rewarded trials, whereas responses to extinguished odors were calculated using a window of ten trials late in the session for each extinguished odor. The fraction of responsive neurons was calculated separately for each odor and averaged across the two odors within each mouse. Colored sectors indicate responsive neurons, and gray sectors indicate the remaining neurons (N = 5 mice). **o,p,** Population PSTHs of CS+ (**o**) or CS- (**p**) neurons in response to rewarded CS+1/2 and extinguished eCS+1/2 during two-odor extinction. Responses were calculated relative to the 5-s pre-odor baseline using the trials described in **n**, averaged across neurons within each mouse and across the two corresponding trial types, and then averaged across mice (N = 5 mice / 5 sessions, n = 3,102 cells). Lines and shading, mean ± s.e.m. across mice. Gray shading, odor presentation. **q,** Trial-by-trial evolution of CS+ (green) and CS- (purple) population activity and anticipatory responding (gray) during two-odor extinction. Neural responses were calculated as the mean baseline-subtracted firing rate of CS+ or CS- neurons on each trial, min-max normalized separately for each population within each mouse across rewarded CS+1/2 trials and subsequent eCS+1/2 trials, then averaged across mice. Anticipatory responding was defined as the presence of at least one lick during the 1-s period preceding expected reward delivery. Lines and shading, mean ± s.e.m. across mice. Vertical dashed line marks the transition from rewarded CS+1/2 to unrewarded eCS+1/2 trials. Linear mixed-effects models with mouse as a random intercept revealed a significant decrease in CS+ population activity (β = -0.01289, p = 1.90 × 10^-14^) and an increase in CS- population activity (β = 0.00748, P = 1.74 × 10^-5^) across extinction trials. Anticipatory responding also decreased (β = -0.06222, p = 0.00955; binomial generalized linear mixed-effects model). **r,s,** Effect of optogenetic activation (**r**, ChR2) or silencing (**s**, eNpHR3.0) of CS- TRAPed neurons on extinction learning. Number of eCS+1 cue presentations required to reach extinction criterion (≤ 20% anticipatory responding) during optogenetically stimulated trials, comparing eYFP controls with ChR2- or eNpHR3.0-expressing mice. Interleaved No Opto trials were also compared between eYFP and effector groups as controls (**Extended Data Fig. 8**). Points represent individual mice; bars indicate mean ± s.e.m. Statistical comparisons were performed using two-tailed Welch’s t-tests between eYFP and effector groups (**r**, No Opto, p = 0.348, Opto, p = 0.00133, eYFP: N = 12 mice, ChR2: N = 16 mice; **s**, No Opto, p = 0.626, Opto, p = 0.0282, eYFP: N = 18 mice, eNpHR3.0: N = 20 mice). **t,** Schematic of experimental paradigm to TRAP neurons activated by the eCS+1 odor for optogenetic manipulation. After mice achieved stable performance on the initial discrimination task, they underwent extinction learning. When anticipatory responding to eCS+1 declined to approximately 40%, they were exposed to only eCS+1 trials and 4-OHT was then administered. **u,** Effect of optogenetic activation of the eCS+1 TRAPed population on anticipatory licking during presentation of the continually-rewarded CS+2 odor. Mean anticipatory licks per trial are shown for interleaved No Opto and Opto CS+2 trials in eYFP control and ChR2-expressing mice. Points indicate individual mice; lines connect paired measurements; bars indicate mean ± s.e.m. Paired two-tailed t-tests were used to compare No Opto and Opto trials within each group (eYFP, N = 8, p = 0.325; ChR2, N = 13, p = 0.00572). (Far right) Optogenetic effect on anticipatory licking, quantified as the within-mouse difference between Opto and No Opto trials (Δ anticipatory licks per trial) for eYFP and ChR2 mice. Points indicate individual mice; bars indicate mean ± s.e.m. (two-sample Welch’s t-test, p = 0.00296).

We also examined the response of the CS+ population to the eCS+1 cue. The CS+1 and CS+2 responses during learned discrimination exhibited extensive overlap (85.8 ± 3.2% of CS+2 responsive cells also respond to CS+1, **Extended Data Fig. 1e**). We therefore used the CS+2 responses that persisted throughout extinction to track eCS+1 responses in the CS+ population. By the end of the first day of extinction, the fraction of CS+ neurons that responded to eCS+1 decreased compared to that observed prior to extinction (from 86.8 ± 7.3% to 52.3 ± 4.2%, **Fig. 3c,e**), and remained diminished on subsequent extinction sessions (session 2: 62.6 ± 7.5%; session 6: 45.0 ± 5.6%, **Fig. 3c,e**, linear mixed-effects model, β = -11.37, p = 0.0059). The magnitude of eCS+1 responses within the CS+ population also diminished by 73.4% by the sixth extinction session (from 8.48 ± 1.53 Hz to 2.26 ± 0.31 Hz, **Fig. 3g,h**, linear mixed-effects model, β = -2.09, p = 1.92 × 10^-4^). The progressive diminution of CS+ population responses and concomitant increase in CS- population responses to eCS+1 as anticipatory licking declined were also evident in a trial-by-trial analysis (**Fig. 3k**). Our model posits that this decrease in CS+ responses to eCS+1 arises from CS- mediated suppression of the CS+ population. This is consistent with our observation that optogenetic activation of the CS- population results in a significant diminution of the response of CS+ cells to CS+ odors.

These changes were also apparent at the population level. Principal component analysis (PCA) revealed that the neural representation of eCS+1 became increasingly similar to the representation of CS- odors and distinct from that of the continually-rewarded CS+2 odor across extinction sessions (**Fig. 3l**). We quantified this transformation using RMS Euclidean distances in the full standardized population space, revealing a significant decrease in the distance between eCS+1 and CS- representations and a corresponding increase in the distance between eCS+1 and CS+2 representations (**Extended Data Fig. 6e**). Consistent with this representational transformation, SVM classifiers trained to distinguish CS+2 from CS- odors increasingly categorized held-out eCS+1 trials as CS- rather than CS+ (**Extended Data Fig. 6f-i**).

In our extinction paradigm, one CS+ odor was extinguished while the second CS+ odor remained rewarded. To determine whether the CS- population would similarly be recruited in the absence of reward, we extinguished both previously rewarded odors simultaneously (**Fig. 3m**). Even when neither CS+ odor remained rewarded, extinction was accompanied by recruitment of the CS- population and diminished responses within the CS+ population, paralleling the loss of anticipatory licking (**Fig. 3n-q, Extended Data Fig. 7a-n**). Thus, recruitment of the pre-existing CS- population during extinction does not require continued reinforcement of a second CS+.

We next asked whether the CS- population is involved in extinction learning. Using the activity-dependent FosTRAP2 strategy described above (**Fig. 2a**), we selectively expressed ChR2 or eNpHR3.0 in neurons activated by CS- odors during learned discrimination, allowing us to manipulate this population during subsequent extinction (**Fig. 3r,s**). Optogenetic activation of the CS- population accelerated extinction, with ChR2-expressing mice reaching extinction criterion significantly earlier than eYFP controls (**Fig. 3r**). Conversely, optogenetic silencing of the CS- population delayed extinction relative to eYFP controls (**Fig. 3s**). These effects were further supported by within-animal comparisons of interleaved laser-on and laser-off trials (**Extended Data Fig. 8a-d**). Conversely, activation of the CS+ population delayed extinction, whereas its silencing accelerated extinction; activation of a randomly TRAPed population had no significant effect (**Extended Data Fig. 8e-m**).

Given that the eCS+1 odor recruits the CS- population and elicits diminished responses in the CS+ population, we next assessed the behavioral consequences of activating neurons responsive to eCS+1. We used FosTRAP2 to tag neurons activated by eCS+1 during extinction learning (**Fig. 3t; Methods**). Optogenetic activation of eCS+1 TRAPed neurons significantly suppressed anticipatory licking to the continually-rewarded CS+2 odor compared with eYFP controls (**Fig. 3u, Extended Data Fig. 8n,o**). Thus, the neuronal ensemble activated by the same odor can elicit opposing behavioral effects, promoting reward-seeking prior to extinction and suppressing reward-seeking during extinction.

Together, these findings demonstrate that the CS+ and CS- populations that emerge during discrimination learning bidirectionally regulate extinction learning. The opposing effects of manipulating these populations suggest that the expression of learned reward-seeking behavior is determined by the balance of activity within the two populations. During extinction, the recruitment of the CS- population by a previously rewarded cue shifts this balance in favor of suppression of CS+ population activity and anticipatory licking. The establishment of an opposing CS- representation during initial discrimination learning may thus afford the animal greater behavioral flexibility than would be achieved by simply eliminating the original CS+ representation.

## Reacquisition reinstates the original CS+ representation and is accompanied by disengagement of the CS- population

Our findings thus far are consistent with our model in which extinction does not involve the erasure of learning, but rather results from suppression of the CS+ population by the CS- population. In such a model, reacquisition of conditioned behavior would be expected to occur far more rapidly than initial discrimination learning. Indeed, mice reacquired anticipatory responding to the previously extinguished CS+1 odor approximately sevenfold faster than during initial acquisition (**Fig. 1d**). We therefore recorded mPFC activity during reacquisition to determine whether the recovery of conditioned behavior involves reactivation of the original CS+ representation and disengagement of the CS- population.

After an initial block of extinction trials, reward was again provided following presentation of the previously extinguished CS+1 odor (**Fig. 4a**). With reacquisition, the fraction of neurons in the CS+ population responsive to CS+1 increased from 39.4 ± 3.8% prior to reacquisition to 66.6 ± 1.2% by the end of the first session and ultimately to 83.9 ± 0.9% in the second session (**Fig. 4b,c, Extended Data Fig. 9a,b**, linear mixed-effects model, β = 23.27, p = 1.26 × 10^-6^). In contrast, the fraction of neurons in the CS- population responsive to this odor declined from 67.1 ± 7.6% to 50.3 ± 2.1% and ultimately to 38.5 ± 10.1% (**Fig. 4b,c, Extended Data Fig. 9c**, linear mixed-effects model, β = -13.52, p = 0.00456). By the second reacquisition session, the mean response amplitude of the CS+ population had increased by 54% (from 3.56 ± 0.56 Hz to 5.48 ± 0.06 Hz, **Fig. 4d,e, Extended Data Fig. 9d,f**, linear mixed-effects model, β = 1.11, p = 0.011), whereas that of the CS- population had decreased by 78% (from 5.73 ± 0.56 Hz to 1.27 ± 0.16 Hz, **Fig. 4f,g, Extended Data Fig. 9e,g**, linear mixed-effects model, β = -1.93, p = 8.92 × 10^-6^).

**Fig. 4.**
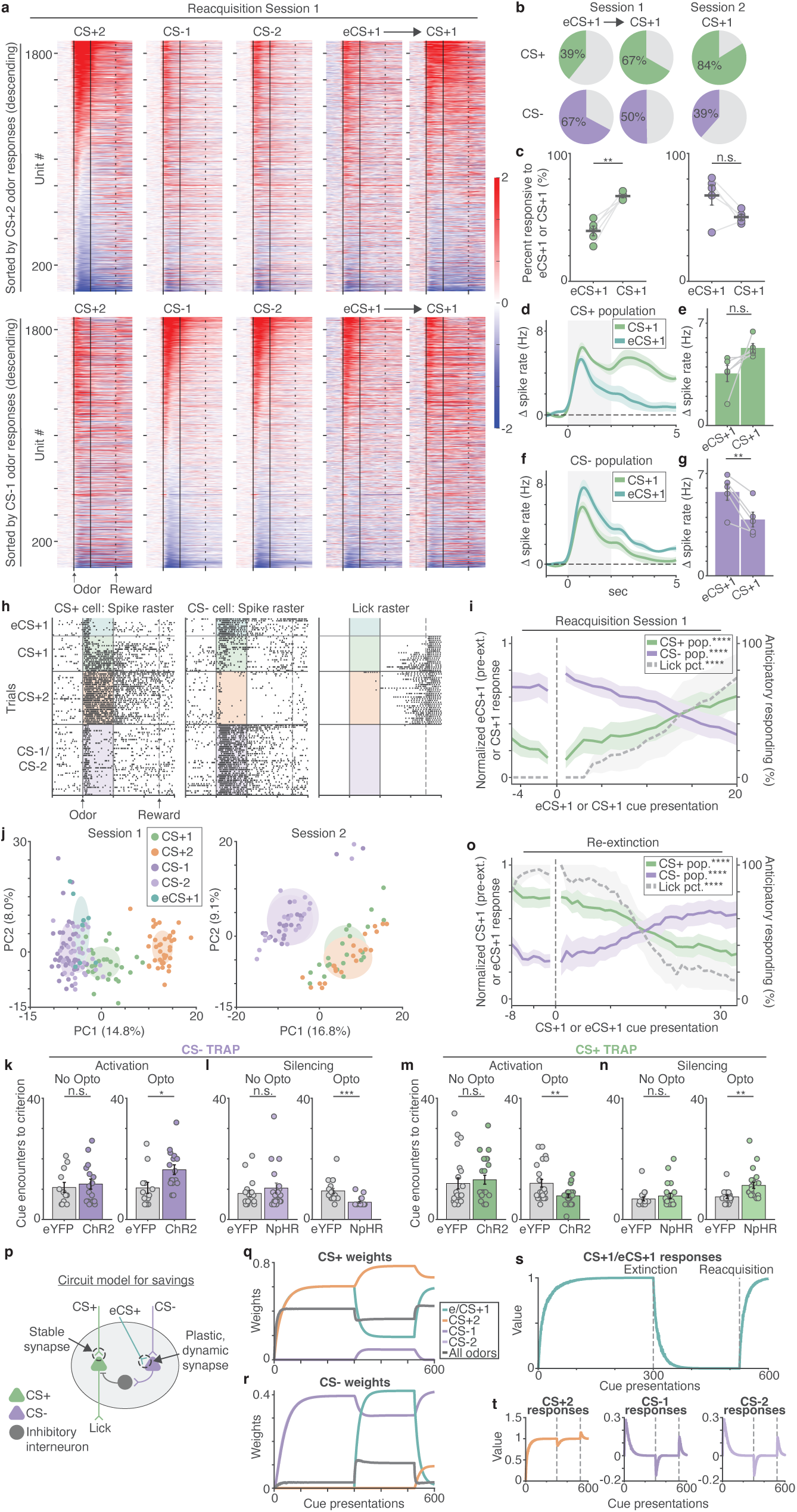
Reacquisition reinstates the original CS+ representation and is accompanied by disengagement of the CS- population. **a**, Trial-averaged, z-scored activity of mPFC neurons during the first session of reacquisition (N = 5 sessions / 5 mice, n = 1,894 cells). (Top) Neurons were sorted by decreasing odor responses to CS+2. Responses during CS+2, CS-1, CS-2, unrewarded eCS+1 and subsequently rewarded CS+1 trials are shown horizontally across with the same ordering. (Bottom) Same dataset as top but neurons were sorted by decreasing odor responses to CS-1. Gray lines indicate odor presentation; reward occurred 3 s after odor offset on reinforced trials. During the first reacquisition session, responses to all extinguished eCS+1 trials and a window of eight CS+1 trials late in the session were analyzed. All CS+1 trials were included in the second reacquisition session. Responses to the remaining odors were calculated using all corresponding trials. **b,** Fraction of CS+ (green) and CS- (purple) neurons exhibiting significant excitatory responses to eCS+1 or CS+1 during reacquisition sessions 1 and 2 (N = 5 mice for session 1, N = 2 mice for session 2). Colored sectors indicate the fraction of neurons significantly excited by the corresponding odor; gray sectors indicate the remaining neurons. Neuronal populations and significant excitatory responses were identified as described previously. **c,** Mouse-level fraction of CS+ (left) or CS- (right) neurons exhibiting significant excitatory responses to eCS+1 or CS+1 during reacquisition session 1. Each point represents the fraction of responsive neurons within one mouse; lines connect paired measurements from the same mouse. Bars indicate mean ± s.e.m. Statistical significance was assessed using two-tailed paired t-tests (CS+, p = 0.00365; CS-, p = 0.0715). **d,** Population PSTH of CS+ neurons in response to eCS+1 (teal) and CS+1 (green) during reacquisition session 1. Responses are expressed as changes in firing rate (Δ spike rate, Hz) relative to the 5-s pre-odor baseline. Lines and shading, mean ± s.e.m. across mice. Gray shading, odor presentation. **e,** Mean baseline-subtracted firing rates of CS+ neurons in response to eCS+1 and CS+1 during reacquisition session 1. Each point represents the mean response of the CS+ population within one mouse; lines connect paired measurements from the same mouse. Bars indicate mean ± s.e.m. Statistical significance was assessed using a two-tailed paired t-test (p = 0.109, N = 5 mice). **f,g,** Similar to **d,e**, but for CS- neurons (**g**, p = 0.00935). **h,** Representative spike rasters from a CS+ neuron (left) and a CS- neuron (middle), with corresponding licking behavior (right) during reacquisition session 1. Each row represents an individual trial, with vertical ticks indicating action potentials or licks. Trials are grouped by odor identity (eCS+1, CS+1, CS+2, and CS-1/CS-2) and ordered chronologically within each group. Shaded regions indicate the 2-s odor presentation; the dotted vertical line in the lick raster indicates expected time of reward delivery. Horizontal lines separate trial blocks. All three rasters are aligned to the same trials. **i,** Trial-by-trial evolution of CS+ (green) and CS- (purple) population activity and anticipatory responding (gray) during reacquisition session 1. Neural responses were calculated as the mean baseline-subtracted firing rate of CS+ or CS- neurons on each trial, min-max normalized separately for each population within each mouse across eCS+1 trials and subsequent rewarded CS+1 trials, then averaged across mice (N = 5 mice). Anticipatory responding was defined as the presence of at least one lick during the 1-s period preceding expected reward delivery. Lines and shading, mean ± s.e.m. across mice. Vertical dashed line marks the transition from unrewarded eCS+1 to rewarded CS+1 trials. Mixed-effects models with mouse as a random intercept revealed a significant increase in CS+ population activity (β = 0.0238, p = 1.46 × 10^-7^), a decrease in CS- population activity (β = -0.0263, p = 1.94 × 10^-12^), and an increase in anticipatory responding (β = 0.265, p = 2.84 × 10^-6^) across reacquisition trials. In a multivariable mixed-effects logistic regression model predicting anticipatory responding from CS+ activity, CS- activity, and trial number, CS+ activity was positively associated with responding (β = 3.570, p = 0.00535), whereas CS- activity was not (β = -0.556, p = 0.728); trial number remained significant (β = 0.193, p = 0.00459). **j,** Representative PCA of odor-evoked population activity during reacquisition sessions 1 and 2. Each point represents the population response on an individual trial, calculated as the change in firing rate during the 2-s odor period relative to the 5-s pre-odor baseline, standardized for each neuron across trials, and projected onto the first two principal components. Shaded ellipses indicate ±1 SD of the trial-by-trial population responses along each PC for each trial type. Percentages indicate variance explained by each component. **k,l,** Effect of optogenetic activation (**k**, ChR2) or silencing (**l**, eNpHR3.0) of CS- TRAPed neurons on reacquisition. Cue encounters to reacquisition criterion (≥80% anticipatory responding) were compared between eYFP and ChR2- (**k**) or eNpHR3.0-expressing (**l**) mice separately for No Opto (left) and Opto (right) trials. Points represent individual mice; horizontal bars and error bars indicate mean ± s.e.m. Two-tailed Welch’s t-test were performed (**k**, No Opto, p = 0.641, Opto, p = 0.0192, eYFP, N = 12 mice, ChR2, N = 16 mice; **l**, No Opto, p = 0.382, Opto, p = 0.000376, eYFP, N = 18 mice, eNpHR3.0, N = 19 mice). **m,n,** Similar to **k,l**, but for CS+ TRAP ChR2- (**m**) or eNpHR3.0-expressing (**n**) cohorts (**m**, No Opto, p = 0.606, Opto, p = 0.00641, eYFP, N = 23 mice, ChR2, N = 24 mice; **n**, No Opto, p = 0.363, Opto, p = 0.0025, eYFP, N = 18 mice, eNpHR3.0, N = 22 mice). **o,** Similar to **i**, during re-extinction. CS+ population activity decreased (β = -0.01516, p = 2.19 × 10^-15^), CS- population activity increased (β = 0.01191, p = 2.93 × 10^-9^), and anticipatory responding decreased (β = -0.17482, p = 1.08 × 10^-8^) across re-extinction trials (mixed-effects models). In the multivariable mixed-effects logistic regression model, CS- activity was negatively associated with anticipatory responding (β = -2.024, p = 0.0466), whereas CS+ activity was not significantly associated with responding (β = 2.060, p = 0.0662); trial number remained significant (β = -0.125, p = 0.000229). **p**, Proposed circuit model for savings. The original CS+ representation is maintained by stable synaptic connections, whereas the CS- population is recruited through plastic synaptic connections during extinction to suppress CS+ population activity and reward-seeking behavior. Reacquisition reinstates the original CS+ representation concurrent with the disengagement of the CS- population. **q,r,** Computational model with plus and minus weights for each odor and another pair of weights for computing the value of any odor. Weights representing the CS+ (top, **q**) and CS- (bottom, **r**) odors during initial discrimination learning, extinction, and reacquisition (starting at cue presentations 1, 300, and 525, respectively) in a four-odor discrimination task. The additional all-odor weights, incorporated to account for the initial generalization of licking to all odors, are also shown (gray). **s,** Effective value of the CS+1 odor across initial discrimination learning, extinction and reacquisition. After extinction, the reacquisition rate is faster than initial learning (i.e., ‘savings’). Anticipatory licking is assumed to occur when the effective value exceeds a threshold. (Compare to Fig. 1c). **t,** Effective values of CS+2 (left), CS-1 (middle), and CS-2 (right) odors. Value of CS+ and CS- odors increases and decreases, respectively, during initial learning, as expected. The model predicts that during extinction, there is a brief devaluation of the remaining odors and that during reacquisition, there is a brief revaluation of these odors, despite their unchanged reinforcement contingencies.

The opposing transformations of these populations were clearly observed at the single-neuron level. A representative CS+ neuron regained robust responses to CS+1 following restoration of reward, while a simultaneously recorded CS- neuron lost its responses to the same cue, coincident with the re-emergence of anticipatory licking (**Fig. 4h**). Thus, the reacquisition of conditioned behavior was accompanied by a reversal in the recruitment of the two opposing neural representations, with the previously extinguished cue once again activating the CS+ population while disengaging the CS- population.

The evolution of these changes in the CS+ and CS- populations were also observed at the population level. We examined how CS+ and CS- population activity evolved in relation to the return of conditioned responding on a trial-by-trial basis. During reacquisition, CS+ population responses to the restored CS+1 cue progressively increased, while CS- population responses decreased, in parallel with the recovery of anticipatory licking (**Fig. 4i**). These changes were accompanied by a transformation in the population representation of CS+1. PCA revealed that the representation of the previously extinguished cue shifted toward that of the consistently rewarded CS+2 odor following reward restoration, with the two representations showing substantial overlap by the second reacquisition session (**Fig. 4j**). Consistent with this transformation, the population distance between CS+1 and CS+2 decreased significantly, and SVM decoding revealed a shift toward CS+ classification (**Extended Data Fig. 9h-l**).

We asked whether optogenetic manipulation of the CS+ and CS- populations had opposing effects on reacquisition learning. We used FosTRAP2 to express ChR2 or eNpHR3.0 in the CS+ or CS- populations established during initial discrimination, and modulated their activity during reacquisition. Optogenetic activation of the CS- population delayed reacquisition, whereas silencing this population accelerated reacquisition relative to eYFP controls (**Fig. 4k,l**). Conversely, activation of the CS+ population accelerated reacquisition, while its silencing delayed reacquisition (**Fig. 4m,n**). These effects were also observed in within-animal comparisons of interleaved laser-on and laser-off trials (**Extended Data Fig. 10a-h**). Manipulation of a randomly TRAPed population had no effect on reacquisition (**Extended Data Fig. 10i-k**). Taken together, these results support our proposed model in which recruitment of the CS- population during extinction suppresses the activity of the CS+ population while preserving prior learning, thereby facilitating rapid reacquisition upon restoration of reward.

The opposing changes in CS+ and CS- population responses during extinction and reacquisition raised the question of whether these changes could be reversed yet again upon subsequent reward omission. Following reacquisition of conditioned behavior, we once again extinguished anticipatory responding to CS+1. As observed during initial extinction, re-extinction was accompanied by recruitment of the CS- population and diminished responses within the CS+ population, in parallel with the decline in anticipatory licking (**Fig. 4o, Extended Data Fig. 11a-m**). Thus, successive rounds of extinction and reacquisition were accompanied by reciprocal changes in the engagement of the two opposing populations.

## A dual-population model implements extinction as new learning and accounts for savings

Classical associative learning models, such as the Rescorla-Wagner model, account for the acquisition and extinction of conditioned responses but do not readily explain why previously extinguished associations can be reacquired more rapidly (‘savings’) than they were initially learned. Subsequent theoretical models have proposed that extinction involves the formation of a second, opposing association rather than erasure of the original memory, and we follow this general idea here^2^. Since our findings suggest that extinction recruits a second, opposing CS- representation that suppresses conditioned behavior while preserving the original CS+ association (**Fig. 4p**), we extended the Rescorla-Wagner framework to incorporate two sets of units corresponding to the CS+ and CS- populations, with the effective value of each odor determined by the difference between their respective CS+ and CS- weights. The model also included a common odor input to account for the initial generalization of anticipatory licking across odors (**Fig. 4q,r; Methods**).

During initial discrimination learning, the model rapidly assigned positive value to all odors through the common odor input, before developing odor-specific CS+ and CS- weights that distinguished rewarded from unrewarded stimuli (**Fig. 4q,r**). During extinction, omission of reward from CS+1 recruited an opposing CS- representation, while the cue’s weight in the CS+ representation diminished, thus reducing the effective value of the extinguished cue without eliminating its original CS+ association (**Fig. 4q-s**). Upon restoration of reward, the CS- contribution diminished, allowing the effective value of CS+1 to recover more rapidly than during initial acquisition, thereby reproducing behavioral savings (**Fig. 4s**). Notably, the model retained differences in the learned weights associated with CS+1 and the consistently rewarded CS+2 odor even after conditioned responding recovered, suggesting that the opposing representations could retain a history of prior extinction even after reacquisition (**Fig. 4q,r**). The model also predicted transient changes in the values of the other odors during extinction and reacquisition, despite their unchanged reinforcement contingencies (**Fig. 4t**). Our computational model thus illustrates how the incorporation of an opposing representation into a classical associative learning framework can account for both the extinction and rapid reacquisition of conditioned behavior, in accord with our data.

## Discussion

Adaptive associations between sensory stimuli and behavioral responses, whether established through evolution or learning, must be stably maintained, yet their expression can be modified when environmental contingencies change. Extinction of learned behavior illustrates this property: conditioned responses diminish when a CS+ cue no longer predicts reinforcement, yet the original association can be rapidly reacquired. Although theoretical models and experimental studies^3,4,8–12^ have supported the view that extinction involves new learning rather than the erasure of prior learning, the neural implementation of this process has remained unclear. Our findings reveal a neural mechanism for the inhibitory learning postulated by Pavlov (1927)^1^. We show that extinction recruits a pre-existing CS- representation, which suppresses CS+ population activity and previously learned reward-seeking behavior. Upon restoration of reward, this CS- representation is disengaged and conditioned behavior is rapidly reacquired.

Previous studies have established that representations of learned value emerge across multiple brain regions, including the OFC, mPFC and striatum. In contrast to the transient CS+ representation observed in the OFC, representations of both rewarded CS+ and unrewarded CS- stimuli persist in the mPFC following learning^13^. Although the role of the CS+ population in driving reward-seeking has been demonstrated^31^, the function of a dedicated CS- population has remained unclear. In principle, an unrewarded stimulus need only fail to elicit activity in the CS+ population to ensure the absence of conditioned behavior. Our findings reveal an essential function for the CS- representation: by negatively regulating the CS+ population, it may serve to sharpen the specificity of reward-seeking behavior. This pre-existing CS- population is also exploited during extinction learning to suppress conditioned behavior without erasing the original association.

Numerous studies have identified key roles for distinct long-range mPFC projections in the regulation of learned behavior^22–30,43^. For example, the mPFC-entorhinal cortex pathway has been implicated in the retrieval of previously learned odor-outcome associations^14^. Moreover, mPFC neurons projecting to the nucleus accumbens and paraventricular thalamus (PVT) exhibit excitatory and inhibitory responses to CS+ cues, respectively, and exert opposing effects on auditory-guided reward-seeking upon optogenetic activation^31^. Our findings reveal a distinct mechanism for the regulation of reward-seeking behavior through the functional interaction of spatially intermingled neuronal populations in the mPFC. Given that the CS- population is predominantly excitatory, its negative regulation of CS+ population activity may be mediated through the recruitment of local inhibitory interneurons. More broadly, this circuit motif may allow learned associations to be maintained while their behavioral expression is flexibly regulated by changes in the relative engagement of the two populations.

The adaptive advantage of this circuit organization becomes particularly apparent during extinction learning. Previous studies have implicated interactions between anatomically distinct brain regions in mediating extinction^3^, while others have identified new neural representations formed during extinction that oppose the expression of the original memory^3,8–11,44^. Here, we show that the new learning that occurs during extinction reflects the formation of an association between a previously rewarded stimulus and an existing CS- representation, rather than the formation of a new neural representation dedicated to extinction. In accord with this, we found that reacquisition was accompanied by rapid reactivation of the original CS+ representation and suppression of the CS- population. Moreover, subsequent reward omission (re-extinction) was accompanied by renewed recruitment of the CS- population and diminution of CS+ population responses. The repeated reversal of population responses across successive changes in reinforcement contingencies illustrates how two opposing representations afford the animal considerable flexibility in its behavioral responses to the same stimulus.

Our extended Rescorla-Wagner model provides a computational framework for understanding these observations. The incorporation of a second, opposing representation into this classical model of associative learning allows extinction to reduce the effective value of a cue without eliminating its original positive association, thereby permitting faster subsequent reacquisition. Thus, a pre-existing opposing CS- representation established during initial discrimination learning provides a potential mechanism for behavioral savings, linking a longstanding theoretical account of extinction as new learning to a neural substrate in the mPFC.

Sensory stimuli that consistently result in appropriate behavioral responses over generations may be evolutionarily fixed such that the behavior becomes innate. In the associative conditioning paradigm we have examined, the sensory stimuli that are associated with reward can vary considerably; thus, the reinforced connection between a sensory stimulus and a behavioral output is not predetermined. However, the expression of both innate and learned behaviors retains considerable flexibility in response to changing contingencies. Evolution has established a common principle of circuit organization for behavioral adaptability, in which one population of neurons reinforced either by evolution or learning links the sensory stimulus to a behavioral output^13,31,45–47^. A second population exists capable of suppressing this behavior. These two populations may comprise a microcircuit within the cortex through which opposing behavioral responses can be elicited depending on context or contingency. This organization affords the animal the ability to suppress a behavior without losing the capacity to express it again. Throughout the lifetime of the animal, these two populations can potentially accommodate a multitude of associations formed through experience. Importantly, these associations need not be fixed but can be continually modified. As we have shown, during extinction, a previously rewarded stimulus can acquire the capacity to engage the CS- population. Thus, these pre-existing representations established during initial discrimination learning themselves provide the neural substrate for subsequent behavioral adaptability.

**Extended Data Fig. 1.**
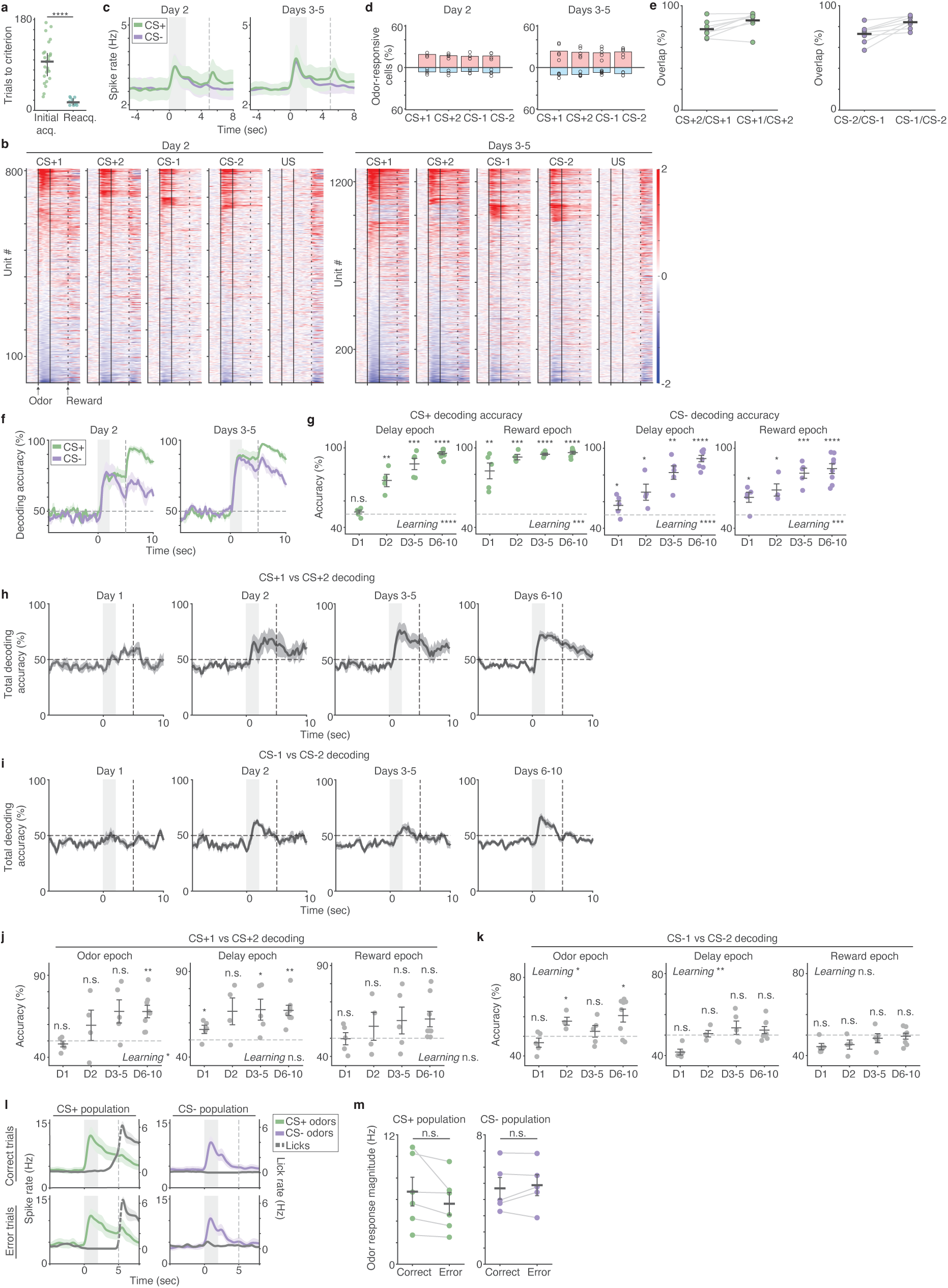
CS+ and CS- representations across learning. **a**, Odor presentations to criterion during initial acquisition (N = 26 mice) and reacquisition (N = 11 mice); bars indicate median. Wilcoxon rank-sum test, p = 2.4 × 10^-6^. **b,** Trial-averaged, z-scored activity of mPFC neurons on Day 2 (left, N = 4 sessions / 4 mice, n = 808 cells) and Days 3-5 (right, N = 7 sessions / 5 mice, n = 1,278 cells). Neurons were sequentially sorted by decreasing odor response to CS+1, CS+2, CS-1 and CS-2 among cells exceeding z > 1. Gray lines indicate odor presentation; reward occurred 3 s after odor offset. **c,** Population responses to CS+ (green) and CS- (purple) odors on Day 2 and Days 3-5. Lines and shading, mean ± s.e.m. across mice. Gray shading, odor presentation; dashed line, reward delivery. **d,** Percentage of neurons significantly excited (pink) or inhibited (blue) by each conditioned odor on Day 2 and Days 3-5 (p < 0.01). Points represent mice; bars, mean. **e,** Degree of overlap between CS+1 and CS+2 odor-responsive cells (left) and CS-1 and CS-2 odor-responsive cells (right). Odor-responsive cells determined as previously indicated (p < 0.01, Wilcoxon rank-sum test, with minimum baseline-subtracted odor firing rate of 0.5 Hz). **f,** SVM decoding of CS+ (green) and CS- (purple) trials from mPFC population activity on Day 2 and Days 3-5 (liblinear, leave-one-out cross-validation). Lines and shading, mean ± s.e.m. across mice; horizontal dashed line, chance (50%). **g,** CS+ (left) or CS- (right) decoding accuracy during the delay and reward epochs across learning. Points represent mice; lines and error bars, mean ± s.e.m. One-sided one-sample t-tests versus 50% chance (from left to right, CS+ delay: p = 0.159, 0.006, 0.0004, 9.0 × 10^-10^; CS+ reward: p = 0.0005, 0.0001, 4.7 × 10^-7^, 2.7 × 10^-10^; CS- delay: p = 0.050, 0.033, 0.002, 2.2 × 10^-7^; CS- reward: p = 0.012, 0.013, 0.0006, 1.7 × 10^-5^). Learning-related increases in decoding accuracy were assessed using one-sided linear mixed-effects trend tests with learning stage as a continuous fixed effect and mouse identity as a random intercept, with Benjamini-Hochberg FDR correction across the six CS+/CS- decoder-by-epoch tests (CS+ delay: p = 2.0 × 10^-13^; CS+ reward: p = 4.7 × 10^-4^; CS- delay: p = 1.6 × 10^-10^; CS- reward: p = 1.4 × 10^-4^). **h,i,** SVM decoding of CS+ (**h**) or CS- (**i**) odor identity across learning (liblinear, leave-one-out cross-validation). Lines and shading, mean ± s.e.m. across mice; horizontal dashed line, chance (50%). **j,k,** CS+ (**j**) or CS- (**k**) odor identity decoding accuracy during the odor, delay and reward epochs across learning. Points represent mice; lines and error bars, mean ± s.e.m. One-sided one-sample t-tests versus 50% chance (from left to right, CS+ odor: p = 0.001; CS+ delay: p = 0.032, 0.023, 0.0003; CS+ reward: p = all n.s.; CS- odor: p = 0.016, 0.008; CS- delay: p = all n.s.; CS- reward: p = all n.s.). Linear learning trends were assessed using linear mixed-effects models with mouse as a random intercept, significance of the Benjamini-Hochberg FDR-corrected learning trend is indicated on each plot (CS+ odor: p = 0.019; CS+ delay: p = n.s.; CS+ reward: p = n.s.; CS- odor: p = 0.018.; CS- delay: p = 0.002; CS- reward: p = n.s.). **l,** Population activity of CS+ (left; N = 6 mice) and CS- (right; N = 5 mice) selective neurons on correct (top) and error (bottom) trials during late learning. Yellow traces show licking behavior. Lines and shading indicate mean ± s.e.m. across mice. Gray shading indicates odor presentation; dotted line indicates reward delivery. **m,** Quantification of odor response magnitude in **l**. Lines connect responses from individual mice; horizontal bars show mean ± s.e.m.. Responses remained significantly above zero on error trials (CS+: p = 0.0015; CS-: p = 0.00084; one-sided one-sample t-tests) and did not significantly differ between correct and error trials (CS+: p = 0.115; CS-: p = 0.454; two-sided paired t-tests).

**Extended Data Fig. 2.**
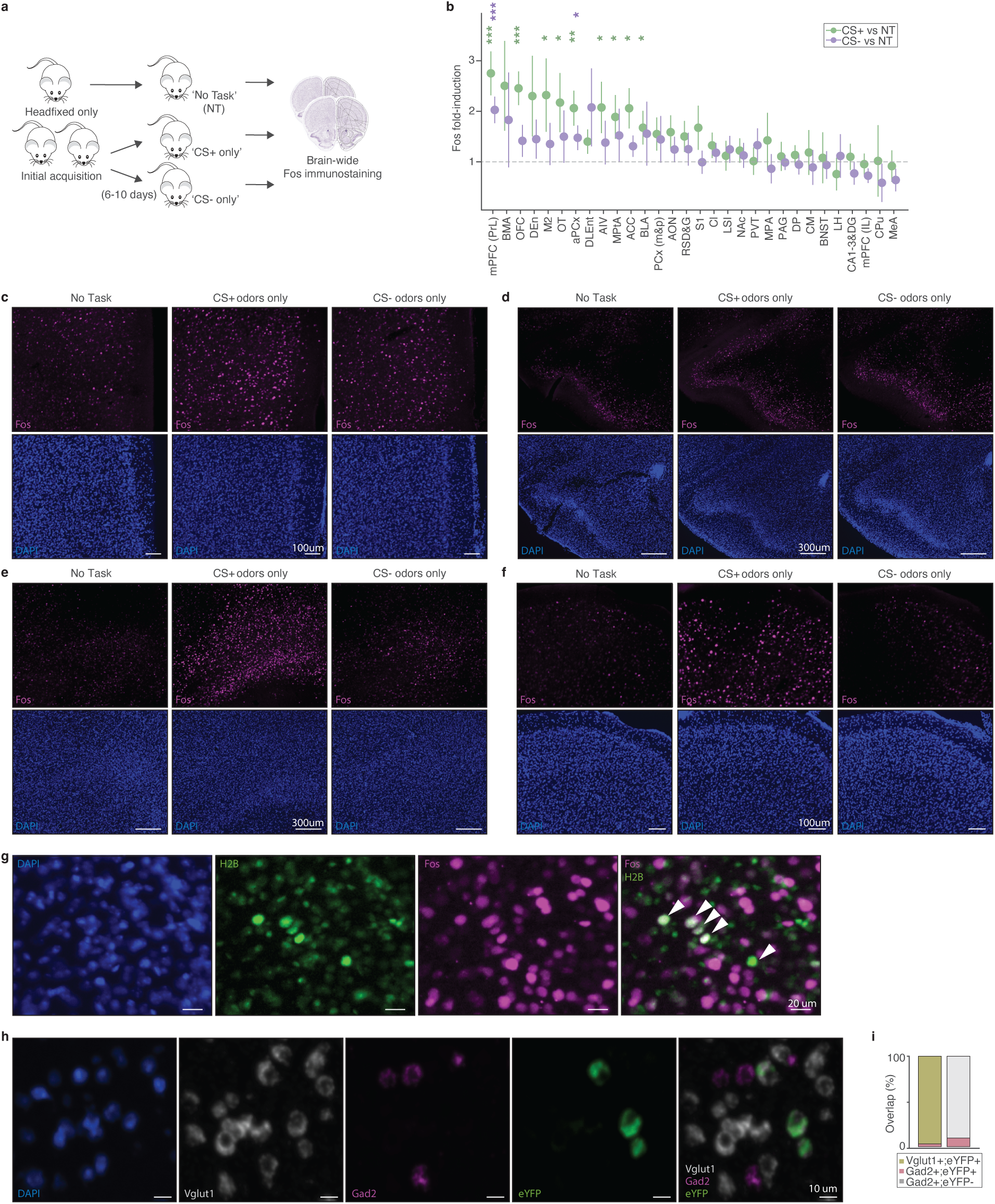
Validation of activity-dependent FosTRAP2 approach for targeting CS+ and CS- populations individually. **a**, Experimental design for brain-wide Fos mapping following presentation of CS+ or CS- cues in trained mice or head-fixation without task presentation (No Task, NT). **b,** Brain-wide Fos induction following CS+ or CS- presentation, expressed as fold induction relative to NT (NT, N = 5 mice; CS+, N = 4 mice; CS-, N = 4 mice). Points indicate mean ± s.e.m. across mice. Of the 30 brain areas quantified, we observed the highest induction of Fos in the mPFC of CS+ and CS- animals compared to NT controls, consistent with the prominent representation of both CS populations in this region and in contrast to other regions such as the OFC and secondary motor cortex (M2), where activity was biased toward rewarded CS+ stimuli. **c-f,** Representative images of Fos immunostaining (magenta) and DAPI (blue) in prelimbic cortex (mPFC, **c**), anterior piriform cortex (aPCx, **d**), ventrolateral orbitofrontal cortex (OFC, **e**), and secondary motor cortex (M2, **f**) of wildtype mice exposed to CS+, CS- or NT conditions. Scale bars,100 μm (**c,f**) or 300 μm (**d,e**). **g,** Representative images showing DAPI (blue), H2B-mCherry (green), and Fos immunostaining (magenta) in mPFC of FosTRAP2;LSL-H2B-mCherry mice following re-exposure to the conditions under which neurons were initially TRAPed (CS+, CS-, or NT). Arrowheads indicate Fos+/H2B+ double-positive cells. Scale bar, 20 μm. **h,** Representative images of fluorescent in situ hybridization showing DAPI (blue), *Vglut1* (white), *Gad2* (magenta), and *eYFP* (green) transcripts in mPFC of FosTRAP2 mice injected with AAV2/1-EF1a-DIO-eYFP and exposed to CS+, CS- or Random TRAP conditions. Scale bar, 10 μm. **i,** Quantification of (left) percentage of *eYFP*+ cells expressing *Vglut1* or *Gad2* and (right) percentage of *Gad2*+ cells expressing *eYFP*. N = 3 mice.

**Extended Data Fig. 3.**
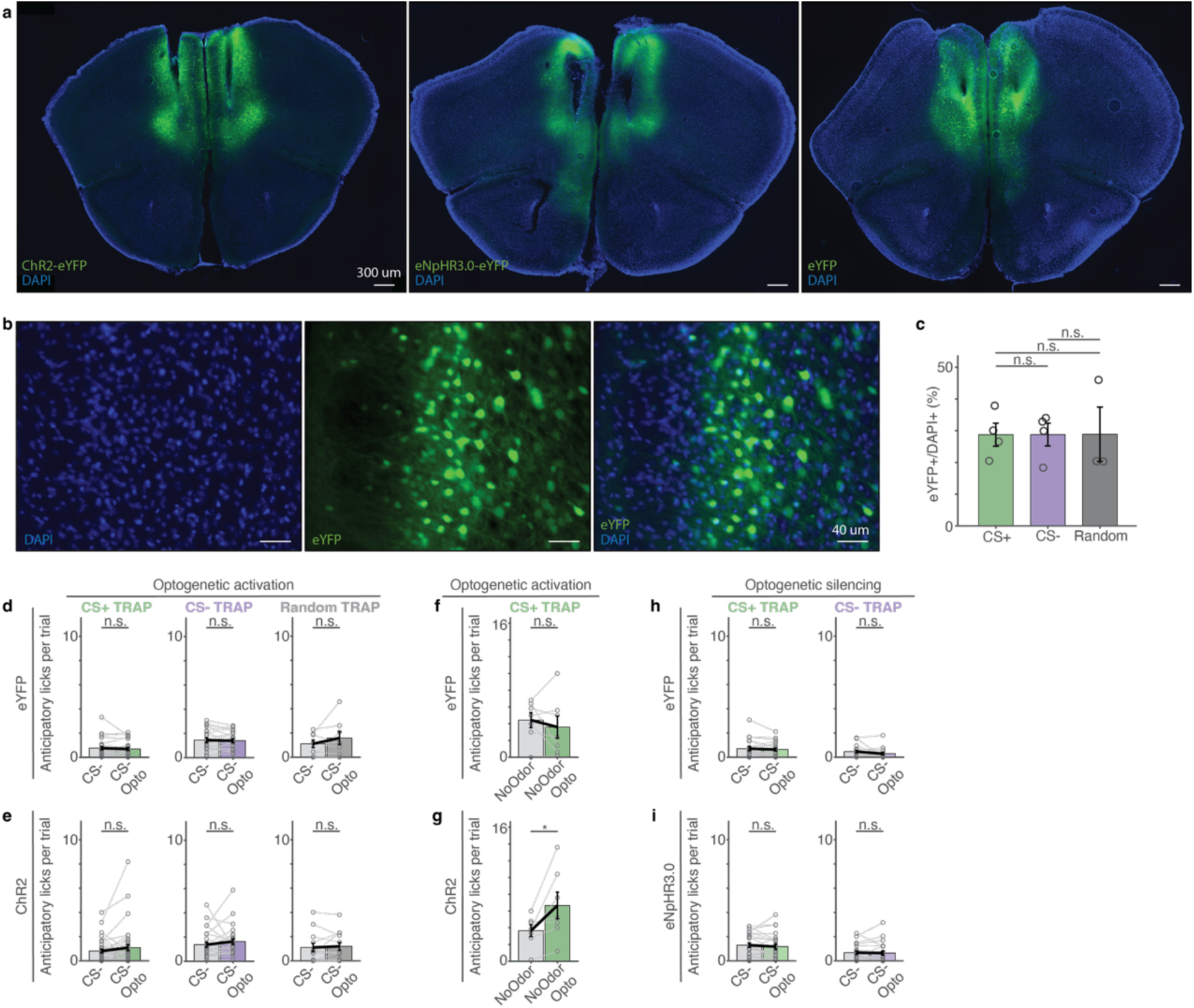
Optogenetic modulation of CS+ and CS- populations produces opposing effects on reward-seeking behavior. **a**, Representative images showing tapered fiber placement and viral expression of ChR2-eYFP, eNpHR3.0-eYFP, or eYFP control, as indicated, in FosTRAP2 optogenetic behavioral cohorts. DAPI (blue); eYFP (green). Scale bars, 300 μm. **b,** Representative higher-magnification images of eYFP expression (green) and DAPI (blue) in mPFC. Scale bar, 40 μm. **c,** Quantification of the percentage of eYFP+ cells among DAPI+ cells in CS+, CS-, and Random TRAP groups. N = 3-4 mice/group; unpaired two-sample t-test; n.s., not significant. **d,e,** Effect of optogenetic activation of CS+ (left), CS- (middle), or randomly (right) TRAPed populations on anticipatory licking during CS- odor presentation. Mean anticipatory licks per trial are shown for interleaved No Opto and Opto CS-1 and CS-2 trials in eYFP control and ChR2-expressing mice. Points indicate individual mice; lines connect paired measurements; bars indicate mean ± s.e.m.. Paired two-tailed t-tests were used to compare No Opto and Opto trials within each group. CS+ TRAP: eYFP, N = 31, p = 0.61; ChR2, N = 40, p = 0.14. CS- TRAP: eYFP, N = 21, p = 0.71; ChR2, N = 27, p = 0.26. Random TRAP: eYFP, N = 8, p = 0.30; ChR2, N = 13, p = 0.61. **f,g,** Similar to **d,e,** but with optogenetic activation of CS+ TRAPed population in the absence of odor presentation. CS+ TRAP: eYFP, N = 7, p = 0.44; ChR2, N = 7, p = 0.043. **h,i,** Similar to **d,e** but with optogenetic silencing (eNpHR3.0). CS+ TRAP: eYFP, N = 21, p = 0.48; eNpHR3.0, N = 24, p = 0.38. CS- TRAP: eYFP, N = 19, p = 0.084; eNpHR3.0, N = 22, p = 0.81.

**Extended Data Fig. 4.**
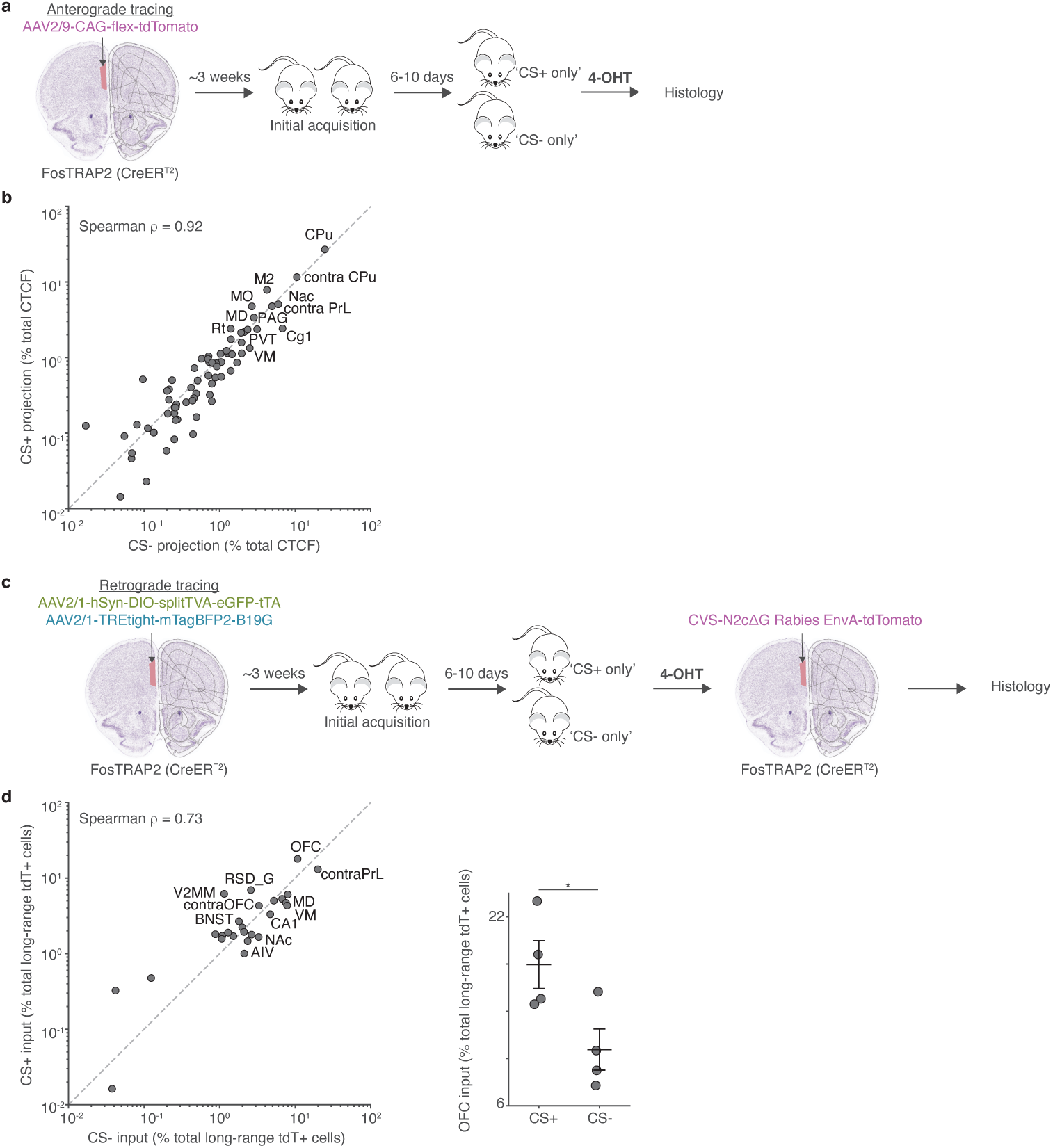
CS+ and CS- populations show broadly similar long-range input and output patterns. **a**, Schematic of anterograde tracing experiment in TRAP2 mice. Cre-dependent cell-filling tdTomato reporter was introduced into the mPFC of TRAP2 mice, allowing for the visualization of the projection targets of either the CS+ or CS- population. **b,** Anterograde reporter fluorescence was quantified across brain sections from CS+ (N = 3 mice) and CS- (N = 4 mice) tracing experiments using FIJI. Anatomical regions were identified with reference to a mouse brain atlas using anatomical landmarks, and background-corrected integrated fluorescence (CTCF) was calculated as integrated density -(ROI area × mean background fluorescence). For each mouse, CTCF for each anatomical structure was summed across sections and normalized to the total CTCF measured across all quantified sections and regions. Values are expressed as a percentage of total CTCF. Scatter plot compares mean regional projection fluorescence between CS+ and CS- populations for the 73 structures quantified in both groups. Axes are logarithmically scaled; dashed line indicates unity. Regional projection fluorescence was strongly correlated between CS+ and CS- populations (Pearson r = 0.973, P = 9.87 × 10⁻⁴⁷; Spearman ρ = 0.917, P < 0.0001). Cg1, cingulate cortex area 1; CPu, caudate putamen; M2, secondary motor cortex; MD, mediodorsal thalamic nucleus; MO, medial orbital cortex; NAc, nucleus accumbens; PAG, periaqueductal gray; PrL, prelimbic cortex; PVT, paraventricular thalamic nucleus; Rt, reticular thalamic nucleus; VM, ventromedial thalamic nucleus; contra, contralateral. **c,** Schematic of monosynaptic retrograde rabies tracing. TRAP2 mice were injected with Cre-dependent TVA and rabies glycoprotein to selectively target either the CS+ or CS- population, followed by delivery of EnvA-pseudotyped, glycoprotein-deleted rabies virus. **d,** Comparison of the distribution of long-range monosynaptic inputs to CS+ and CS- populations measured using glycoprotein-deleted rabies tracing. For each mouse, tdTomato+ cells were quantified within individual anatomical regions and expressed as a percentage of the total number of tdTomato+ cells quantified across all long-range input regions in that mouse. Labeling within the local injection region was excluded from analyses of long-range inputs. Each point represents the mean normalized input from one anatomical structure across mice within each group (CS+, N = 4 mice; CS-, N = 4 mice). Dashed line indicates unity. Long-range input distributions were correlated between CS+ and CS− populations (Spearman ρ = 0.728, P = 4.06 × 10⁻⁵; 26 structures represented in both groups). AIV, ventral agranular insular cortex; BNST, bed nucleus of the stria terminalis; CA1, hippocampal CA1; MD, mediodorsal thalamic nucleus; NAc, nucleus accumbens; OFC, orbitofrontal cortex; PrL, prelimbic cortex; RSD_G, retrosplenial dysgranular/granular cortex; V2MM, secondary visual cortex, mediomedial area; VM, ventromedial thalamic nucleus, contra, contralateral. **e,** Relative OFC input to CS+ and CS- populations. Each point represents one mouse and indicates the number of tdTomato+ cells in OFC as a percentage of the total number of tdTomato+ cells across long-range input regions in that mouse. CS+: 17.95 ± 2.03%; CS-: 10.76 ± 1.74% (mean ± s.e.m.; n = 4 mice per group; two-sided Welch’s unpaired t-test, t(5.87) = 2.69, p = 0.037).

**Extended Data Fig. 5.**
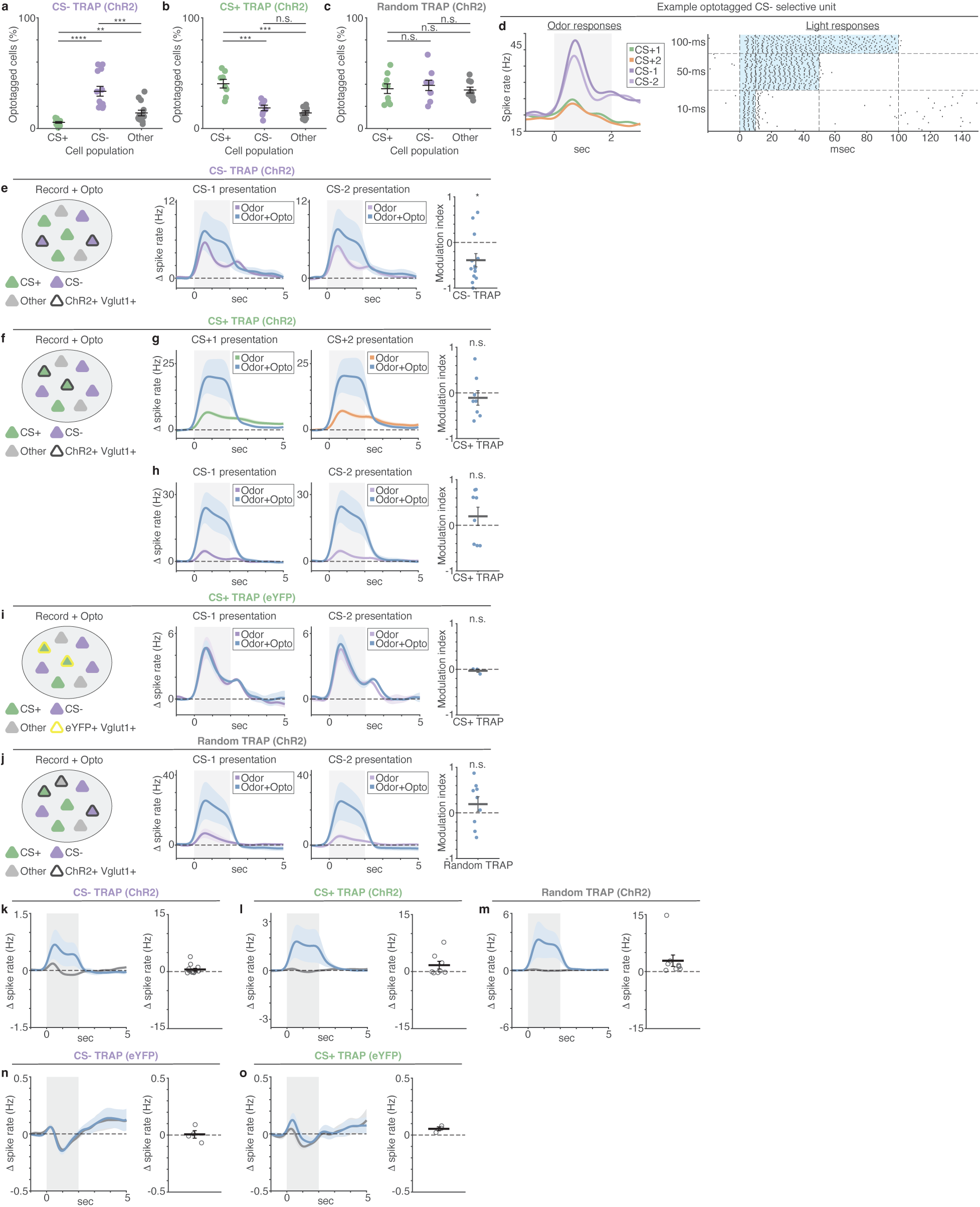
Functional characterization of TRAP-defined mPFC populations with simultaneous optogenetics and electrophysiology. **a-c**, Optotagging of functionally defined neuronal populations in CS- TRAP (ChR2) (a), CS+ TRAP (ChR2) (b), and Random TRAP (ChR2) (c) mice. Shown is the percentage of neurons within each functional population (CS+, CS-, and Other) that were identified as optotagged. Each point represents one mouse; horizontal lines indicate means. Statistical significance was assessed using paired two-tailed t-tests with Benjamini-Hochberg false discovery rate (FDR) correction for the three pairwise comparisons (CS+ versus CS-, CS+ versus other, and CS- versus other). CS- TRAP (a, N = 13 mice); CS+ vs CS-: p = 6.3 × 10^-5^; CS+ vs other: p = 0.0054; and CS- vs other: p = 0.0002. CS+ TRAP (b, N = 8 mice); CS+ vs CS-: p = 9.7 × 10^-4^; CS+ vs other: p = 7.6 × 10^-4^; and CS- vs other: p = 0.053. Random TRAP (c, N = 9 mice); CS+ vs CS-: p = 0.59; CS+ vs other: p = 0.74; and CS- vs other: p = 0.59. **d**, Example optotagged CS- selective neuron. Left, PSTHs showing responses of an example neuron to CS+1, CS+2, CS-1, and CS-2 odors. Lines indicate mean; gray shading indicates the odor presentation period. Right, spike raster showing responses of the same neuron to 10-ms, 50-ms, and 100-ms light pulses, demonstrating reliable light-evoked spiking. **e**, Left, Schematic of simultaneous high-density electrophysiological recordings and optogenetic stimulation in CS- TRAP (ChR2) mice. Filled symbols indicate CS+, CS-, and other cells; outlined symbols indicate optotagged Vglut1+ neurons. Right, Population PSTHs show responses of non-optotagged CS- neurons to CS-1 and CS-2 odors presented without or with optogenetic stimulation of CS- TRAPed neurons. Lines indicate mean and shading indicates s.e.m.; gray shading indicates the odor presentation period. Right, optogenetic modulation index of CS- responses, quantified for individual mice (N = 13 mice; two-tailed one-sample t-test versus 0, p = 0.020). **f**, Schematic of simultaneous high-density electrophysiological recordings and optogenetic stimulation in CS+ TRAP (ChR2) mice. Filled symbols indicate CS+, CS-, and other cells; outlined symbols indicate optotagged Vglut1+ neurons. **g**, Population PSTHs show responses of non-optotagged CS+ neurons to CS+1 and CS+2 odors presented without or with optogenetic stimulation of CS+ TRAPed neurons. Lines indicate mean and shading indicates s.e.m.; gray shading indicates the odor presentation period. Right, optogenetic modulation index of CS+ responses, quantified for individual mice (N = 8 mice; two-tailed one-sample t-test versus 0, p = 0.52). **h**, Population PSTHs show responses of CS- neurons to CS-1 and CS-2 odors presented without or with optogenetic stimulation of CS+ TRAPed neurons. Lines indicate mean and shading indicates s.e.m.; gray shading indicates the odor presentation period. Right, optogenetic modulation index of CS- responses, quantified for individual mice (N = 8 mice; two-tailed one-sample t-test versus 0, p = 0.36). **i**, Same as f,h but for CS+ TRAP mice expressing eYFP rather than ChR2 (N = 3 mice; p = 0.48). **j**, Same as f,h but following optogenetic stimulation of a randomly TRAPed population expressing ChR2 (N = 9 mice; p = 0.27). **k-o**, Effect of optogenetic stimulation on non-odor-responsive neurons. Left, Population PSTHs show responses of non-odor-responsive, non-optotagged neurons averaged across all trial types (CS+1, CS+2, CS-1, and CS-2) in the absence (gray) or presence (blue) of optogenetic stimulation in CS- TRAP (ChR2) (k), CS+ TRAP (ChR2) (l), Random TRAP (ChR2) (m), CS- TRAP (eYFP) (n), and CS+ TRAP (eYFP) (o) mice. Responses were averaged across cells within each recording session, across sessions within each mouse, and finally across mice. Lines indicate mean across mice and shading indicates s.e.m.; gray shading indicates the odor presentation period. Right, Optogenetic modulation index of non-odor-responsive neurons, quantified for individual mice. Non-odor-responsive neurons were defined as neurons with an absolute baseline-subtracted odor response of <0.5 Hz to each of the four odors in the absence of optogenetic stimulation.

**Extended Data Fig. 6.**
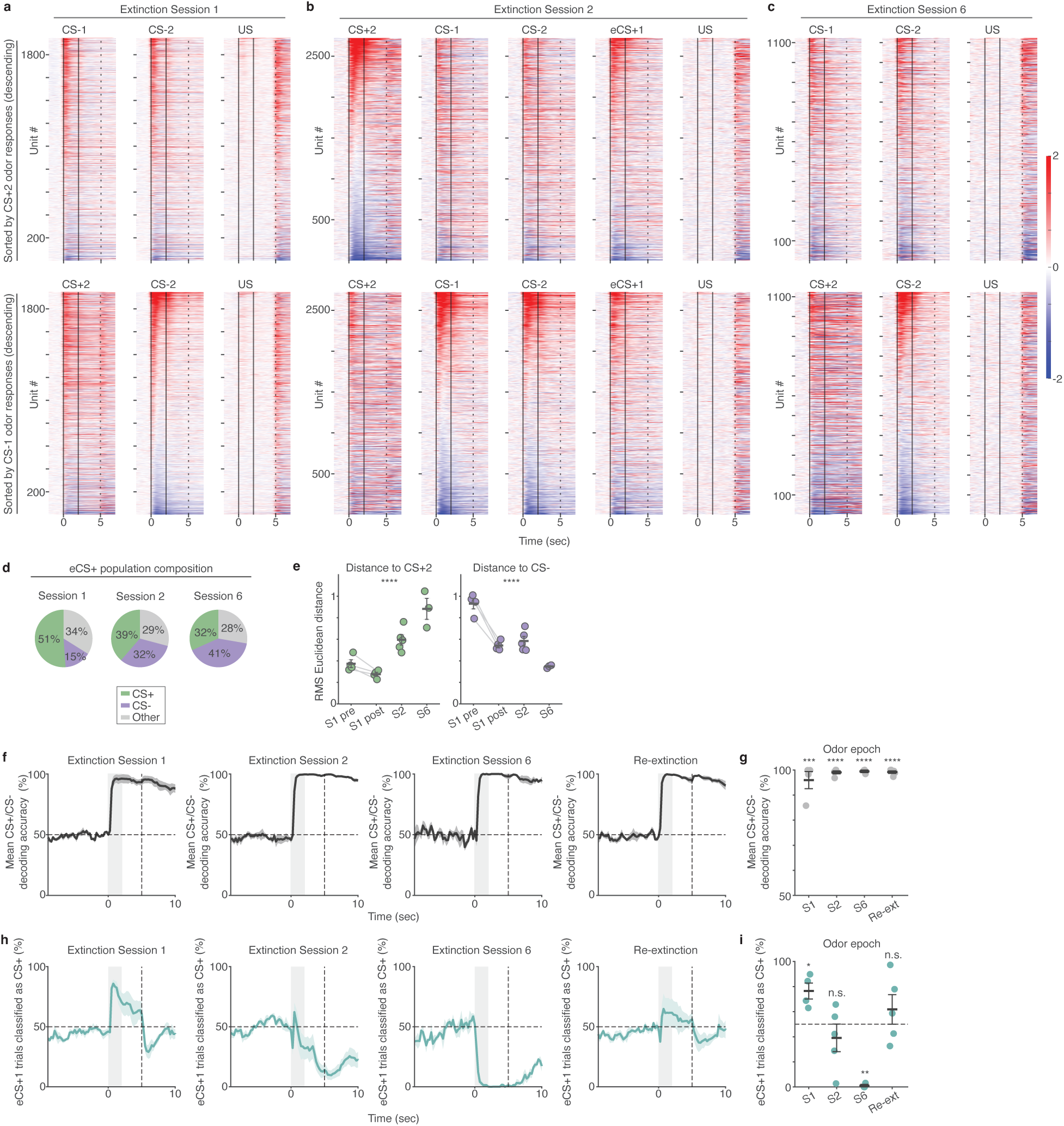
Recruitment of CS- population and suppression of CS+ population during 1-odor extinction learning. **a-c**, Trial-averaged, z-scored activity of mPFC neurons during extinction sessions 1, 2, and 6 (session 1: N = 4 sessions / 4 mice, n = 1,946 cells; session 2: N = 5 sessions / 5 mice, n = 2,723 cells; session 6: N = 3 sessions / 3 mice, n = 1,123 cells). (Top) Neurons were sorted by decreasing odor responses to CS+2. Responses during different trial types are shown as indicated with the same ordering for each session. (Bottom) Same dataset as top but neurons were sorted by decreasing odor responses to CS-1. Responses during different trial types are shown as indicated with the same ordering for each session. Gray lines indicate odor presentation; reward occurred 3 s after odor offset on reinforced trials. **d,** Composition of the eCS+1-responsive neuronal population during extinction sessions 1, 2, and 6. Each sector represents the mean percentage of eCS+1-responsive neurons classified as CS+, CS-, or neither (Other), calculated separately for each mouse and then averaged across mice (N = 4, 5, and 3 mice, respectively). **e,** Population representational distances during extinction, measured as RMS Euclidean distances between the CS+1/eCS+1 population odor responses and maintained CS+ or CS-1/2 population odor responses across session 1 before extinction (S1 pre; N = 4 mice), session 1 after extinction (S1 post; N = 4), session 2 (S2; N = 5), and session 6 (S6; N = 3). Each point represents one mouse; lines connect paired measurements from the same mouse. Horizontal lines and error bars indicate mean ± s.e.m. Changes in representational distances were assessed using linear mixed-effects models with extinction stage coded as a continuous predictor and mouse identity as a random intercept. Distance to CS- decreased across stages (β = -0.1688, p = 1.52 × 10^-5^), whereas distance to CS+ increased (β = 0.1773, p = 8.91 × 10^-5^). **f,** SVM decoding accuracy of CS+ versus CS- trials across extinction sessions 1, 2, and 6 and re-extinction (liblinear, leave-one-out cross-validation). Lines and shading, mean ± s.e.m. across mice; horizontal dashed line, chance (50%). **g,** Decoding accuracy quantified during 2-s odor epoch. Points represent individual mice; bars indicate mean ± s.e.m. One-sided one-sample t-tests versus 50% chance (from left to right, S1: N = 4 mice, p = 4.4 × 10^-4^; S2: N = 5 mice, p = 6.2 × 10^-8^; S6: N = 3 mice, p = 5.3 × 10^-5^; Re-ext: N = 5 mice, p = 3.4 × 10^-8^). **h,** Classification of held-out eCS+1 trials by SVM classifiers trained to distinguish CS+2 from CS-1/2 trials across extinction sessions 1, 2 and 6 and re-extinction (**f**). Shown is the percentage of eCS+1 trials classified as CS+. Lines and shading, mean ± s.e.m. across mice; horizontal dashed line, chance (50%). **i,** Percentage of eCS+1 trials classified as CS+ during the 2-s odor epoch. Points represent individual mice; bars indicate mean ± s.e.m. Two-sided one-sample t-tests versus 50% chance (from left to right, S1: p = 0.0228; S2: p = 0.4049; S6: p = 0.0010; Re-ext: p = 0.03919).

**Extended Data Fig. 7.**
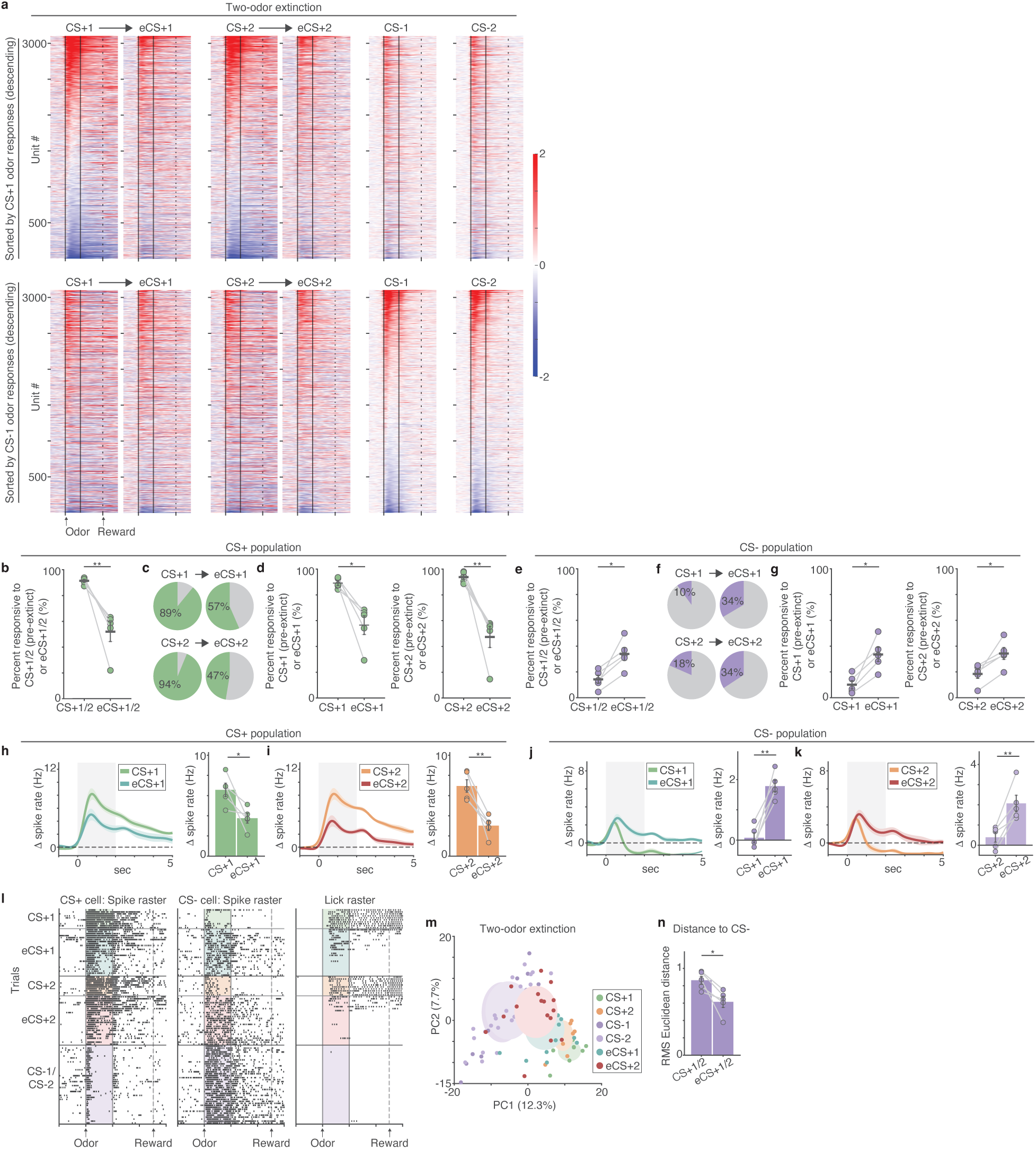
Two-odor extinction paradigm similarly led to the recruitment of CS- population and suppression of CS+ population. **a**, Trial-averaged, z-scored activity of mPFC neurons during two-odor extinction (N = 5 sessions / 5 mice, n = 3,102 cells). (Top) Neurons were sorted by decreasing odor responses to CS+1. Responses during different trial types are shown as indicated with the same ordering across heatmaps presented horizontally. (Bottom) Same dataset as top but neurons were sorted by decreasing odor responses to CS-1. Responses to rewarded CS+ odors were calculated using all rewarded trials, whereas responses to extinguished odors were calculated using a window of ten trials late in the session for each extinguished odor. Gray lines indicate odor presentation; reward occurred 3 s after odor offset. **b**, Fraction of CS+ neurons exhibiting significant excitatory responses to rewarded CS+1/2 (averaged across CS+1 and CS+2) or extinguished eCS+1/2 (averaged across eCS+1 and eCS+2). Each point represents the fraction of responsive CS+ neurons within one mouse; lines connect paired measurements from the same mouse. Bars indicate mean ± s.e.m. (Two-tailed paired t-test, p = 0.00854, N = 5 mice). **c**, Fraction of CS+ neurons exhibiting significant excitatory responses to CS+1/eCS+1 or CS+2/eCS+2. **d**, Similar to b, except shown separately for CS+1/eCS+1(left) and CS+2/eCS+2 (right). Two-tailed paired t-tests were performed (left, p = 0.0125; right, p = 0.00804). e-g, Similar to b-d for CS- population (**e**, p = 0.0145; g (left), p = 0.0155; g (right), p = 0.0146). h,i, Population PSTH of CS+ neurons in response to (h) CS+1 (green) and eCS+1 (teal) or (i) CS+2 (orange) and eCS+2 (red) during two-odor extinction. Corresponding mean baseline-subtracted odor firing rates shown to the right, where each point represents the mean response of the CS+ population within one mouse; lines connect paired measurements from the same mouse. Bars indicate mean ± s.e.m. Statistical significance was assessed using a two-tailed paired t-test (h, p = 0.033; i, p = 0.00935). j,k, Similar to h,i, but for CS- population (j, p = 0.00305; k, p = 0.00771). l, Representative spike rasters from a CS+ neuron (left) and a CS- neuron (middle), with corresponding licking behavior (right) during two-odor extinction. Each row represents an individual trial, with vertical ticks indicating action potentials or licks. Trials are grouped by odor identity (CS+1, eCS+1, CS+2, eCS+2, and CS-1/CS-2) and ordered chronologically within each group. Shaded regions indicate the 2-s odor presentation; the dotted vertical line in the lick raster indicates reward delivery time. Horizontal lines separate trial blocks. All three rasters are aligned to the same trials. m, Representative PCA of odor-evoked population activity during two-odor extinction. Each point represents the population response on an individual trial, calculated as the change in firing rate during the 2-s odor period relative to the 5-s pre-odor baseline, standardized for each neuron across trials, and projected onto the first two principal components. Shaded ellipses indicate ±1 SD of the trial-by-trial population responses along each PC for each trial type. Percentages indicate variance explained by each component. n, Population representational distances during two-odor extinction, measured as RMS Euclidean distances in the full standardized neuronal population space between the CS+1/2 or eCS+1/2 population odor responses and CS-1/2 population odor responses. Each point represents one mouse; lines connect paired measurements from the same mouse. Horizontal lines and error bars indicate mean ± s.e.m (two-tailed paired t-test: p = 0.0212).

**Extended Data Fig. 8.**
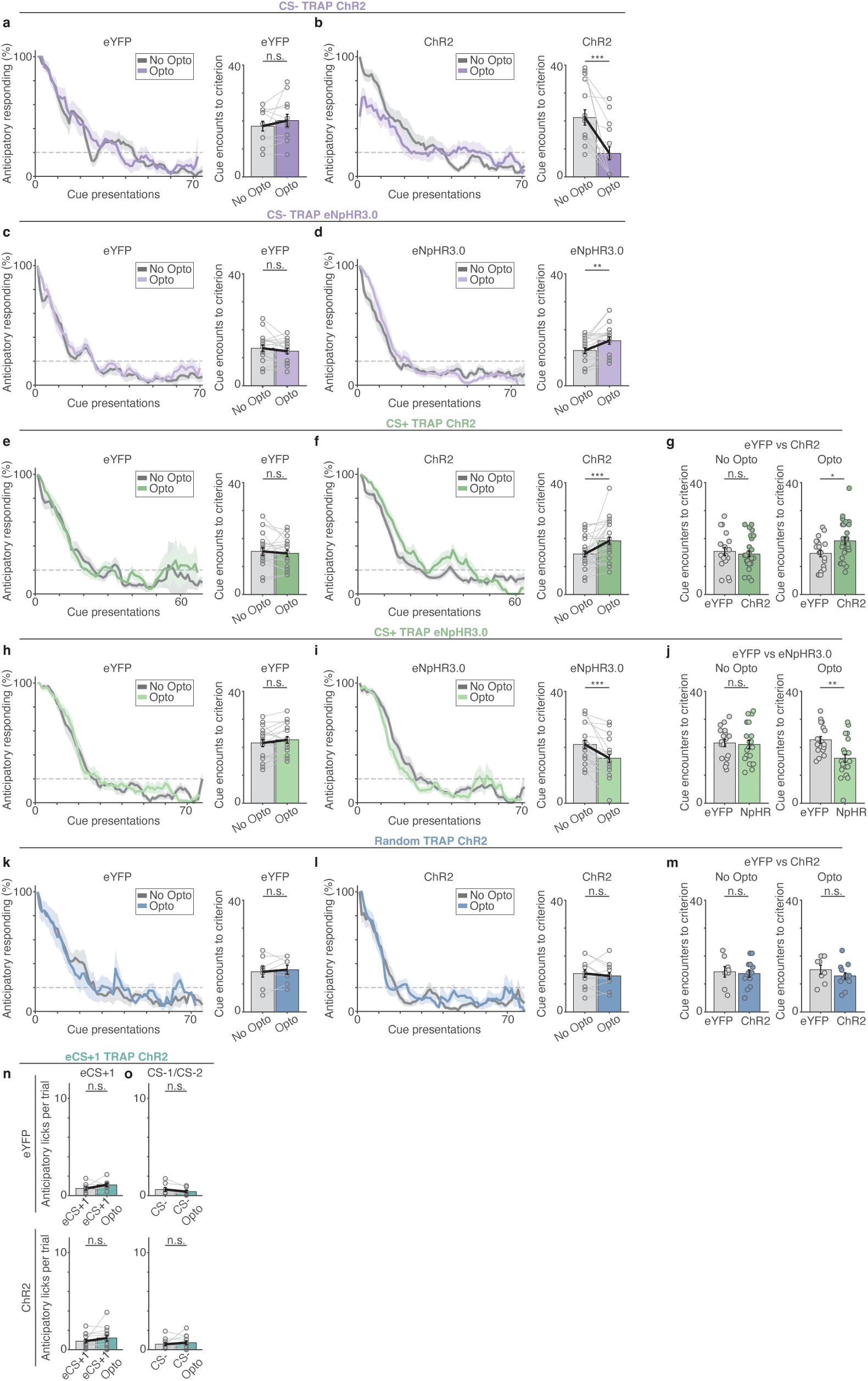
Effects of optogenetic manipulation of TRAPed neuronal populations on extinction learning. **a,b**, Extinction trajectories for CS- TRAP mice expressing eYFP (**a**) or ChR2 (**b**), showing the percentage of eCS+1 trials with anticipatory responding, plotted against successive condition-specific cue encounters for No Opto and Opto trials. For each mouse, anticipatory responding was calculated as the percentage of trials with at least one anticipatory lick within a backward-looking window of 50 global trials, considering only trials of the corresponding stimulation condition. Performance values were sampled at each successive presentation of that condition and averaged across mice. Lines indicate mean ± s.e.m.; the dashed horizontal line denotes the 20% extinction criterion. Only cue encounters with data from at least three mice are displayed (**a**, N = 12 mice; **b**, N = 16 mice). Adjacent plots show the number of condition-specific eCS+1 cue encounters required to reach extinction criterion, comparing No Opto and Opto trials within each group. Each point represents one mouse, with lines connecting paired observations; bars indicate mean ± SEM. Optogenetic stimulation did not significantly affect extinction in eYFP mice (paired two-tailed t-test, p = 0.299), but decreased eCS+1 cue encounters to criterion in ChR2-expressing mice (paired two-tailed t-test, p = 0.000596). **c,d,e,f,h,i,k,l**, Similar to **a,b**, but for CS- TRAP eNpHR3.0, CS+ TRAP ChR2, CS+ TRAP eNpHR3.0, and random TRAP ChR2 cohorts (**c**, N = 18 mice, p = 0.254; **d**, N = 20 mice, p = 0.00103; **e**, N = 20 mice, p = 0.512; **f**, N = 30 mice, p = 0.000624; **h**, N = 18 mice, p = 0.248; **i**, N = 23 mice, p = 0.000101; **k**, N = 8 mice, p = 0.497; **l**, N = 13 mice, p = 0.416). **g,** CS+ TRAP between-group comparisons. Cue encounters to extinction criterion were compared between eYFP and ChR2-expressing mice separately for No Opto (left) and Opto (right) trials. No significant difference was observed for No Opto trials (p = 0.607), whereas ChR2-expressing mice required significantly more Opto cue encounters to reach criterion than eYFP controls (p = 0.0113; two-tailed Welch’s t-tests). Points represent individual mice; horizontal bars and error bars indicate mean ± s.e.m. **j,m**, Similar to **g**, but for CS+ TRAP eNpHR3.0 and random TRAP ChR2 cohorts (**j**, No Opto, p = 0.779, Opto, p = 0.00105; **m**, No Opto, p = 0.798, Opto, p = 0.286). **n,o,** Effect of optogenetic activation of eCS+1 TRAPed population on anticipatory licking during eCS+1 (**n**) or CS-1/2 (**o**) odor presentation. Mean anticipatory licks per trial are shown for interleaved No Opto and Opto eCS+1 (**n**) or CS-1/2 (**o**) trials in eYFP control (top) and ChR2-expressing (bottom) mice. Points indicate individual mice; lines connect paired measurements; bars indicate mean ± s.e.m. Paired two-tailed t-tests were used to compare No Opto and Opto trials within each group (eCS+1: eYFP, N = 8 mice, p = 0.137; ChR2, N = 13 mice, p = 0.235. CS-1/2: eYFP, p = 0.122; ChR2, p = 0.357).

**Extended Data Fig. 9.**
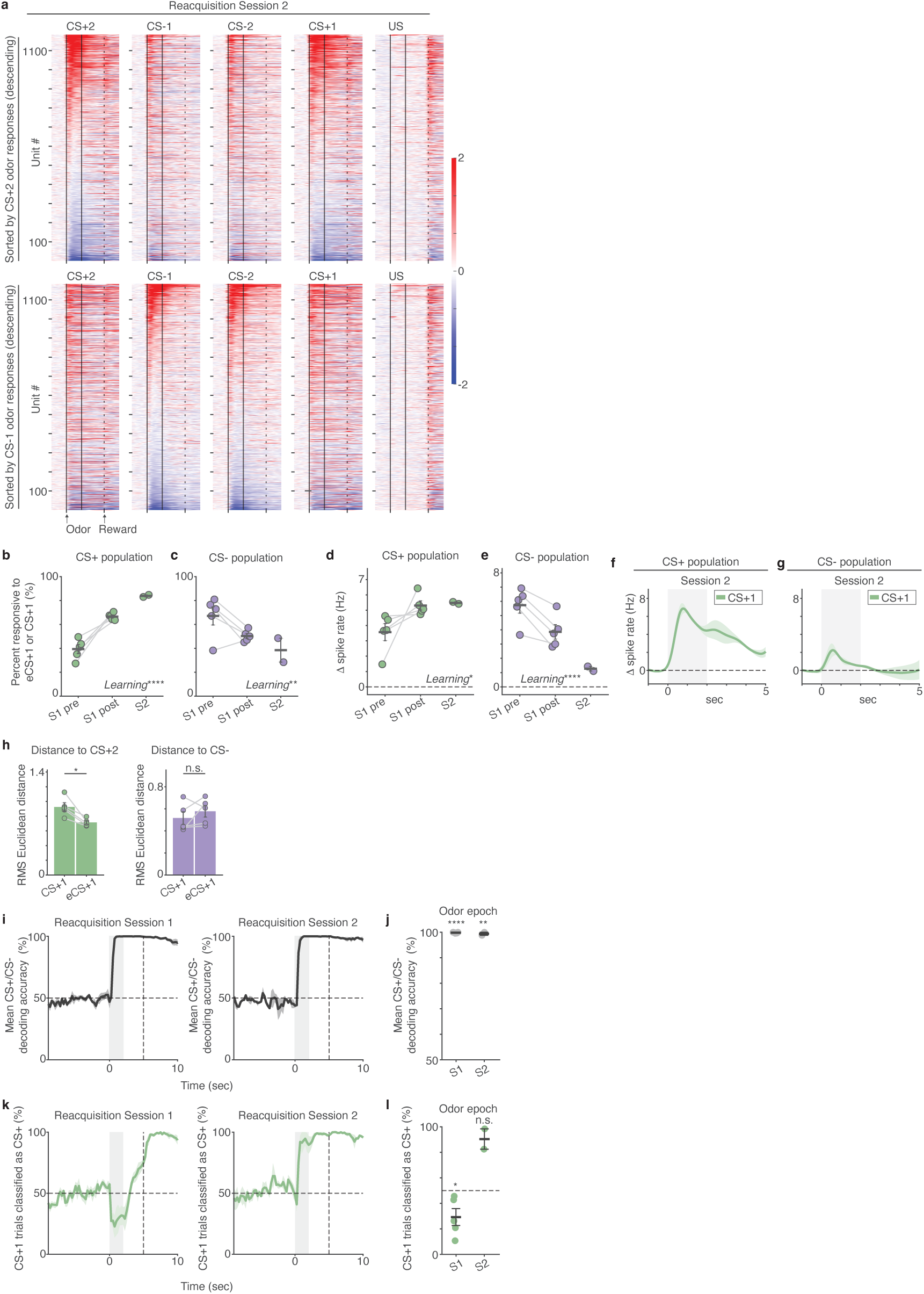
Reinstatement of CS+ population activity and suppression of CS- population activity during reacquisition learning. **a**, Trial-averaged, z-scored activity of mPFC neurons during reacquisition session 2 (N = 2 sessions / 2 mice, n = 1,183 cells). (Top) Neurons were sorted by decreasing odor responses to CS+2. Responses during different trial types are shown as indicated, with heatmaps horizontally across preserving the same ordering. (Bottom) Same dataset as top but neurons were sorted by decreasing odor responses to CS-1. Gray lines indicate odor presentation; reward occurred 3 s after odor offset on reinforced trials. b,c, Fraction of CS+ (b) and CS- (c) neurons exhibiting significant excitatory responses to eCS+1 or CS+1 across reacquisition sessions 1 and 2. Changes in the fraction of responsive neurons were assessed using linear mixed-effects models with reacquisition stage (session 1 before reward restoration, session 1 after reward restoration, and session 2) as an ordinal fixed effect and mouse identity as a random intercept (b, CS+, β = 23.27, p = 1.26 × 10^-6^; c, CS-, β = -13.52, p = 0.00456; N = 5 and 2 mice for sessions 1 and 2, respectively). d,e, Mean baseline-subtracted firing rates (Δ firing rate, Hz) of CS+ (d) and CS- (e) neurons in response to eCS+1 or CS+1 across reacquisition sessions 1 and 2. Changes in response amplitude were assessed using linear mixed-effects models as described in b,c (d, CS+, β = 1.11, p = 0.011; e, CS-, β = −1.93, p = 8.92 × 10⁻⁶). f,g, Population PSTH of CS+ (f) or CS- (g) neurons in response to eCS+1 (teal) and CS+1 (green) during reacquisition session 2. Responses are expressed as changes in firing rate (Δ spike rate, Hz) relative to the pre-odor baseline. Lines and shading, mean ± s.e.m. across mice. Gray shading, odor presentation. h, Population representational distances during reacquisition session 1, measured as RMS Euclidean distances in the full standardized neuronal population space between the CS+1/eCS+1 population odor responses and maintained CS+2 or CS-1/2 population odor responses. Each point represents one mouse; lines connect paired measurements from the same mouse. Horizontal lines and error bars indicate mean ± s.e.m. Two-tailed paired t-tests were performed (left, p = 0.0144; right, p = 0.343). i, SVM decoding accuracy of CS+2 versus CS-1/2 trials across reacquisition sessions 1 and 2 (liblinear, leave-one-out cross-validation). Lines and shading, mean ± s.e.m. across mice; horizontal dashed line, chance (50%). j, Decoding accuracy quantified during 2-sec odor epoch. Points represent individual mice; bars indicate mean ± s.e.m. One-sided one-sample t-tests versus 50% chance (S1: N = 5 mice, p = 2.5 × 10^-11^; S2: N = 2 mice, p = 0.0039). k, Classification of held-out CS+1 trials by SVM classifiers trained to distinguish CS+2 from CS-1/2 trials across reacquisition sessions 1 and 2 (i). Shown is the percentage of trials classified as CS+. Lines and shading, mean ± s.e.m. across mice; horizontal dashed line, chance (50%). l, Percentage of trials classified as CS+ during the 2-s odor epoch. Points represent individual mice; bars indicate mean ± s.e.m. Two-sided one-sample t-tests versus 50% chance (S1: p = 0.0349; S2: p = 0.124).

**Extended Data Fig. 10.**
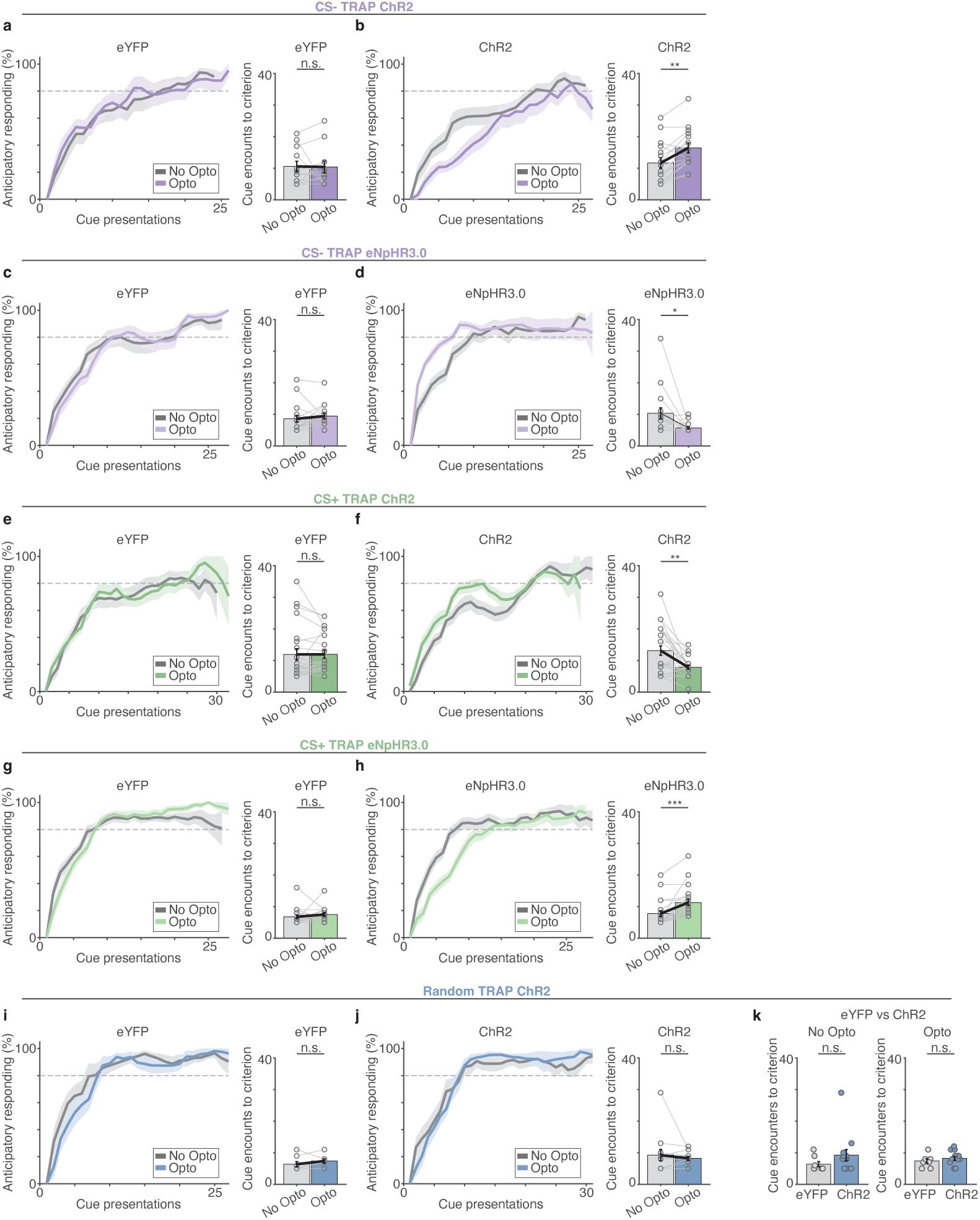
Effects of optogenetic manipulation of TRAPed neuronal populations on reacquisition learning. **a,b**, Reacquisition trajectories showing the percentage of CS+1 trials with anticipatory responding, plotted against successive condition-specific cue encounters for No Opto and Opto trials. For each mouse, anticipatory responding was calculated as the percentage of trials with at least one anticipatory lick within a backward-looking window of 50 global trials, considering only trials of the corresponding stimulation condition. Performance values were sampled at each successive presentation of that condition and averaged across mice. Lines indicate mean ± s.e.m.; the dashed horizontal line denotes the 80% reacquisition criterion. Only cue encounters with data from at least three mice are displayed (**a**, N = 12 mice; **b**, N = 16 mice). Adjacent plots show the number of condition-specific CS+1 cue encounters required to reach reacquisition criterion, comparing No Opto and Opto trials within each group. Each point represents one mouse, with lines connecting paired observations; bars indicate mean ± SEM. Optogenetic stimulation did not significantly affect reacquisition in eYFP mice (paired two-tailed t-test, p = 0.922), but increased CS+1 cue encounters to criterion in ChR2-expressing mice (paired two-tailed t-test, p = 0.00164). **c-j**, Similar to **a,b**, but for CS- TRAP eNpHR3.0, CS+ TRAP ChR2, CS+ TRAP eNpHR3.0, and random TRAP ChR2 cohorts (**c**, N = 18 mice, p = 0.352; **d**, N = 19 mice, p = 0.0124; **e**, N = 23 mice, p = 0.964; **f**, N = 24 mice, p = 0.00107; **g**, N = 18 mice, p = 0.372; **h**, N = 22 mice, p = 9.16 × 10^-5^; **i**, N = 8 mice, p = 0.2; **j**, N = 13 mice, p = 0.506). **k,** Between-group comparisons. Cue encounters to reacquisition criterion were compared between eYFP and ChR2-expressing mice separately for No Opto (left) and Opto (right) trials in random TRAP cohort. Points represent individual mice; horizontal bars and error bars indicate mean ± s.e.m. Two-tailed Welch’s t-tests were performed (left, p = 0.166; right, p = 0.373).

**Extended Data Fig. 11.**
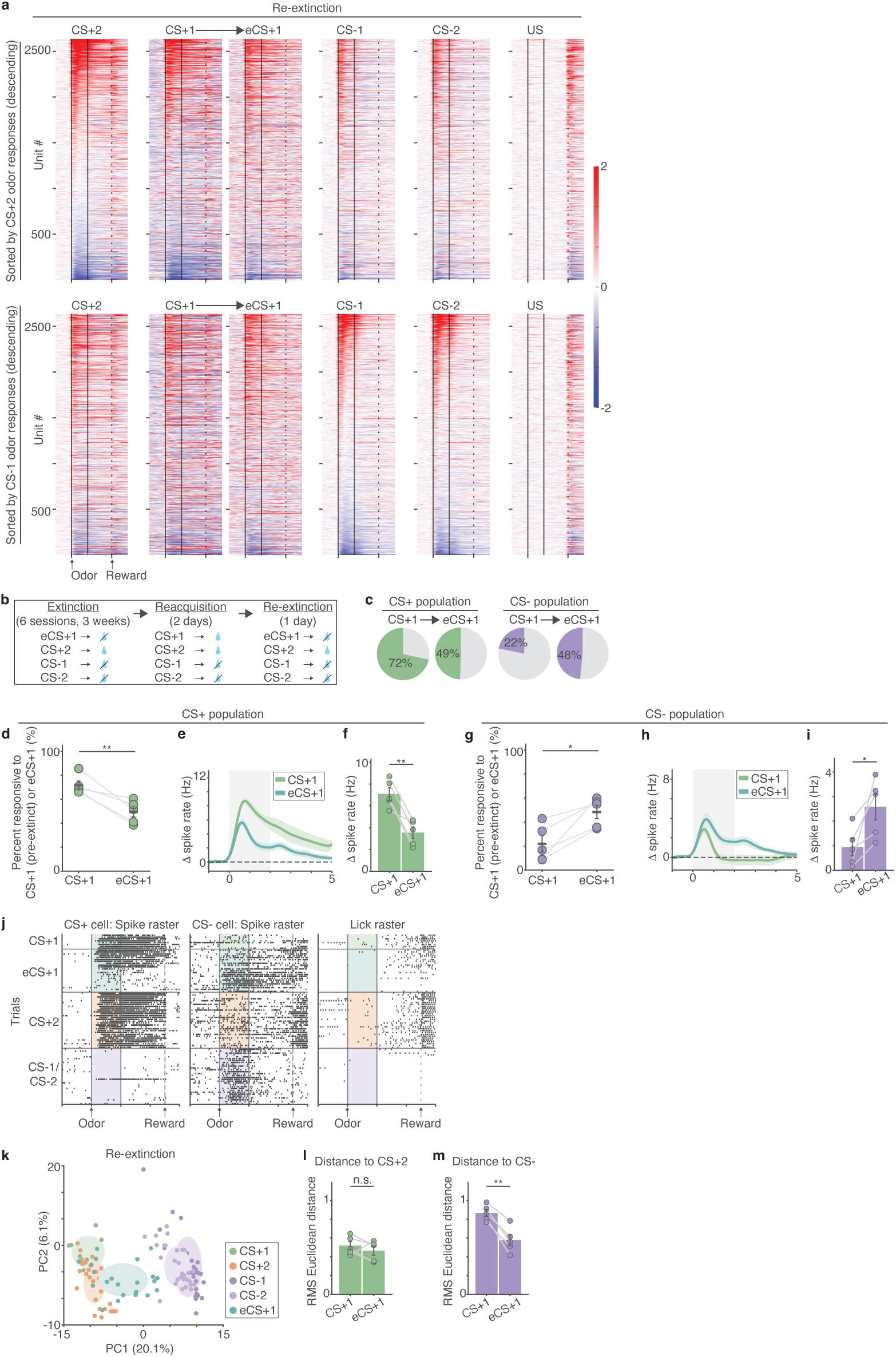
Re-extinction similarly involves the recruitment of CS- population and suppression of CS+ population. **a**, Trial-averaged, z-scored activity of mPFC neurons during re-extinction (N = 5 sessions / 5 mice, n = 2,635 cells). (Top) Neurons were sorted by decreasing odor responses to CS+2. Responses during different trial types are shown as indicated with the same ordering across heatmaps presented horizontally. (Bottom) Same dataset as top but neurons were sorted by decreasing odor responses to CS-1. Gray lines indicate odor presentation; reward occurred 3 s after odor offset on reinforced trials. Responses to all rewarded CS+1 trials and a window of eight eCS+1 trials late in the session were analyzed. Responses to the remaining odors were calculated using all corresponding trials. **b,** Schematic of the behavioral paradigm for re-extinction. Following initial extinction (6 sessions over 3 weeks), mice underwent reacquisition (2 consecutive days), during which reward delivery was reinstated for CS+1, followed by re-extinction, during which CS+1 was again presented without reward (eCS+1). CS+2 remained rewarded throughout, whereas CS-1 and CS-2 remained unrewarded. **c,** Fraction of CS+ (green) and CS- (purple) neurons exhibiting significant excitatory responses to CS+1 or eCS+1 during re-extinction. Colored sectors indicate responsive neurons, and gray sectors indicate the remaining neurons (N = 5 mice). **d,** Fraction of CS+ neurons exhibiting significant excitatory responses to rewarded CS+1 or extinguished CS+1 (eCS+1). Each point represents the fraction of responsive CS+ neurons within one mouse; lines connect paired measurements from the same mouse. Bars indicate mean ± s.e.m. (Two-tailed paired t-test, p = 0.00887, N = 5 mice). **e,** Population PSTH of CS+ neurons in response to CS+1 (green) and eCS+1 (teal) during re-extinction. Responses are expressed as changes in firing rate (Δ spike rate, Hz) relative to the pre-odor baseline. Lines and shading, mean ± s.e.m. across mice. Gray shading, odor presentation. **f,** Mean baseline-subtracted firing rates of CS+ neurons in response to CS+1 and eCS+1 during re-extinction. Each point represents the mean response of the CS+ population within one mouse; lines connect paired measurements from the same mouse. Bars indicate mean ± s.e.m. Statistical significance was assessed using a two-tailed paired t-test (p = 0.00496, N = 5 mice). **g-i,** Similar to **d-f** but for CS- population (Two-tailed paired t-tests: **g,** p = 0.0158; **i,** p = 0.0343). **j,** Representative spike rasters from a CS+ neuron (left) and a CS- neuron (middle), with corresponding licking behavior (right) during re-extinction. Each row represents an individual trial, with vertical ticks indicating action potentials or licks. Trials are grouped by odor identity (CS+1, eCS+1, CS+2, and CS-1/CS-2) and ordered chronologically within each group. Shaded regions indicate the 2-s odor presentation; the dotted vertical line in the lick raster indicates time of expected reward delivery. Horizontal lines separate trial blocks. All three rasters are aligned to the same trials. **k,** Representative PCA of odor-evoked population activity during re-extinction. Each point represents the population response on an individual trial, calculated as the change in firing rate during the 2-s odor period relative to the 5-s pre-odor baseline, standardized for each neuron across trials, and projected onto the first two principal components. Shaded ellipses indicate ±1 SD of the trial-by-trial population responses along each PC for each trial type. Percentages indicate variance explained by each component. **l,m,** Population representational distances during re-extinction, measured as RMS Euclidean distances in the full standardized neuronal population space between the CS+1/eCS+1 population odor responses and continually-rewarded CS+2 or CS-1/2 population odor responses. Each point represents one mouse; lines connect paired measurements from the same mouse. Horizontal lines and error bars indicate mean ± s.e.m. Two-tailed paired t-tests were performed (**l,** p = 0.364; **m,** p = 0.00135).

## Data availability

Data will be made available upon reasonable request to the corresponding authors.

## Code availability

Code will be made available upon reasonable request to the corresponding authors.

## Acknowledgements.

We thank all members of the Axel laboratory for discussions and critical feedback during the course of this work; Adriana Nemes, Miriam Gutierrez and Melina D’Arduini for laboratory support; Amy Yang Ji for assistance with histology; Tanya Tabachnik and Chaim Sallah at the Zuckerman Institute’s Instrumentation Core for technical design and support; and Humberto Avila and Darcy Peterka at the Zuckerman Institute’s Cellular Imaging Platform for guidance with imaging and analysis. This work was supported by NIH/NIMH grant K99 MH142674 (E.-L.Y.), a Simons Foundation Society of Fellows Junior Fellowship (E.-L.Y.), and a 2025 Brain & Behavior Research Foundation (BBRF) Young Investigator Grant (E.-L.Y.).

## Author contributions

E.-L.Y. and R.A. conceived and designed the project. E.-L.Y. designed, executed and analyzed behavioral, electrophysiological and optogenetic experiments, with input on all aspects from R.A. and L.F.A. E.-L.Y., M.B., and D.J.C. designed and validated the activity-dependent genetic strategy for accessing the CS+ and CS- populations. M.B., and D.J.C. performed behavioral optogenetic experiments and histological analyses. E.-L.Y. and M.B. designed, and M.B. executed and analyzed the brain-wide Fos mapping and anatomical tracing experiments. L.F.A. conceived and developed the computational model, with input from E.-L.Y and R.A. E.-L.Y. and R.A. wrote the manuscript with input from all authors.

## Methods

### Animals

Animals were handled according to protocols approved by the Columbia University Institutional Animal Care and Use Committee and were in accordance with federal guidelines. The following mouse lines were used: C57BL/6J (Jax 000664), FosTRAP2 (Jax 030323), Rosa26 LSL-H2B-mCherry (Jax 023139), and Vglut1-FlpO (Jax 034422). FosTRAP2 and Vglut1-FlpO lines were backcrossed for a minimum of 5 generations before use.

Mice were housed in ventilated micro-isolator cages in a temperature- and humidity-controlled environment under a reverse 12 h light/dark cycle, with water and food provided ad libitum. Both male and female littermate mice between the ages of 2-8 months were used in similar proportions and divided between control and experimental groups for all experiments conducted.

### Stereotaxic surgery

Mice were anesthetized by isoflurane inhalation (3-4% induction, 1% maintenance) and positioned within a stereotaxic frame (Kopf Model 1900). Animal temperature was maintained at 37°C by a heat pad. Fur around the scalp area was removed using a shaver and sterilized with three alternating washes of betadine and 70% ethanol.

For electrophysiological experiments, the coordinates for subsequent Neuropixels probe insertion into the prelimbic region of the mPFC were marked on the skull (medial/lateral, ML: 0.3 mm; anterior/posterior, AP: 2.0 mm for Neuropixels 1.0 or AP: 1.7-2.3 mm for Neuropixels 2.0; dorsal/ventral, DV: -1.7 mm). No craniotomy was performed during the headplate surgery. A custom 3D-printed headplate was attached to the skull using dental cement (Metabond, Parkell). A stainless steel bone screw with an attached gold pin was implanted over the cerebellum to serve as the ground and reference electrode during electrophysiological recordings. Mice received postoperative analgesia (buprenorphine XR, 3.25 mg/kg) and were allowed to recover for 1-2 weeks before undergoing water restriction and behavioral training as described below. On the day of recording, mice were anesthetized and repositioned within the stereotaxic frame 4-8 h before recording. Dexamethasone (2 mg/kg) was administered via intramuscular injection, and a craniotomy was performed above the previously marked coordinates.

For optogenetic experiments, small bilateral craniotomies were made above the prelimbic mPFC (medial/lateral, ML: ± 0.3 mm; anterior/posterior, AP: 2.0 mm; dorsal/ventral, DV: -1.6 mm) to allow for bilateral viral injections using glass pipettes pulled to a tip diameter of roughly 50 μm. AAV virus was injected at 150 nL/min and the pipette was left in place for 5 min upon completion of viral infusion to allow for viral spreading. Tapered optical fibers (200 μm core diameter, 0.37 numerical aperture, 1-mm active length; Doric Lenses) were implanted bilaterally into the mPFC. A metal headplate was attached to the skull to allow for head-fixation. The optical fibers and headplate were secured using dental cement, and postoperative analgesia was administered as described above. Mice were allowed to recover for at least three weeks before the start of behavioral training.

### Viral vectors and titers

All AAVs used in this study were purchased from Addgene. Unless otherwise specified, viruses were injected at a volume of 500 nL per hemisphere. The viral vectors, serotypes, original titers, and dilutions (where applicable) were as follows: pAAV-EF1a-DIO-hChR2(H134R)-EYFP (Addgene 20298-AAV1, 2.30E+13 gc/mL), pAAV-EF1a-DIO-EYFP (Addgene 27056-AAV1, 2.50E+13 gc/mL, 1:4 dilution), pAAV-hSyn-Con/Fon-hChR2-EYFP (Addgene 55645-AAV9, 2.15E+13 gc/mL), pAAV-hSyn-Con/Fon-eYFP (Addgene 55650-AAV8, 2.40E+13 gc/mL, 1:2 dilution), pAAV-Ef1a-DIO eNpHR 3.0-EYFP (Addgene 26966-AAV1, 2.10E+13 gc/mL), pAAV-CAG-flex-tdTomato (Addgene 28306-AAV9, 1.90E+13 gc/mL, 1:3 dilution), pAAV-syn-FLEX-splitTVA-EGFP-tTA (Addgene 100798-AAV1, 2.00E+13 gc/mL, 1:235 dilution, 250 nL), and pAAV-TREtight-mTagBFP2-B19G (Addgene 100799-AAV1, 2.50E+13 gc/mL, 1:15 dilution, 250 nL).

For monosynaptic rabies tracing, EnvA-pseudotyped, glycoprotein-deleted rabies virus expressing tdTomato (RABV CVS-N2cΔG-tdTomato-EnvA; Zuckerman Institute Molecular Tools Core, Lot #068) was injected at a volume of 300 nL.

### Behavioral paradigm

Mice were water-restricted for 5-7 days before the start of behavioral training, and were maintained at 85-90% body weight throughout the study. Supplemental water was provided up to 1.5 mL per day after training.

Awake, head-fixed mice underwent a classical appetitive trace conditioning paradigm in which they were trained to discriminate rewarded CS+1 and CS+2 odors from unrewarded CS-1 and CS-2 odors as previously described^13^. Mice were positioned on a linear treadmill and presented with odor stimuli through a custom olfactometer. Odor delivery and water reward were controlled using Bpod. Licking was monitored using Bpod’s optical lickometer.

The four odors were presented in pseudorandom order for 2 s, followed by a 3-s trace interval before water delivery on CS+ trials. Water-only (US) trials were interleaved, and the intertrial interval was 17–20 s. Each session consisted of 80–100 trials. Odorants were diluted to 2% (v/v) in mineral oil (Sigma-Aldrich, M5904) and further diluted 1:1 with carrier air during delivery. The odorants were α-pinene (CS+1; Sigma-Aldrich, P45680), methyl salicylate (CS+2; Sigma-Aldrich, M6752), (R)-(+)-limonene (CS-1; Sigma-Aldrich, 183164), and eucalyptol (CS-2; Sigma-Aldrich, C80601).

Following initial acquisition, reward was omitted for CS+1 (hereafter eCS+1), while all other reinforcement contingencies remained unchanged. Mice underwent six extinction sessions over three weeks (80-120 trials per session). Reward was subsequently restored to CS+1 during reacquisition and, in a subset of mice, omitted again following two sessions of reacquisition. For electrophysiological experiments, sessions in which reinforcement contingencies changed began with a block of ∼40 trials under the preceding contingency. In two-odor extinction experiments, reward was omitted for both CS+1 and CS+2 following an initial block of learned discrimination trials.

Anticipatory responding was defined as at least one lick during the final 1 s of the trace interval and quantified over the most recent ten presentations of each odor. Criterion for initial acquisition was ≥80% responding averaged across CS+ odors and ≤20% across CS- odors; extinction and reacquisition criteria were ≤20% responding to eCS+1 and ≥80% responding to CS+1, respectively. Criteria were required to be met on two consecutive relevant odor presentations. Trials to criterion were expressed as the mean number of presentations per conditioned odor for initial acquisition and the number of CS+1 presentations for extinction and reacquisition. For visualization, behavioral trajectories were averaged across mice and smoothed using a Gaussian window.

### Electrophysiological recordings and spike sorting

Acute extracellular recordings were performed in awake, head-fixed mice using Neuropixels 1.0 or 2.0 probes (IMEC). Probes were coated with DiI for histological verification of recording sites and lowered into the prelimbic mPFC using a motorized micromanipulator (Sensapex) at 200 µm/min. Probes were advanced 100 µm beyond the target depth (∼1.7 mm), retracted to the target depth, and allowed to settle for ∼10 min before recording. The craniotomy was covered with an artificial cerebrospinal fluid (ACSF)/agarose mixture prepared as described previously^34^ and a layer of silicone oil to prevent drying.

Neural signals were acquired using SpikeGLX at 30 kHz, with a separate local field potential (LFP) band acquired at 2.5 kHz tor Neuropixels 1.0 recordings. Behavioral signals were acquired using a data acquisition system (National Instruments) at 10 kHz and synchronized with electrophysiological recordings using the IMEC synchronization signal. Raw data were processed using a modified version of the Allen Institute extracellular electrophysiology spike sorting pipeline adapted for SpikeGLX (https://github.com/jenniferColonell/ecephys_spike_sorting). Spike sorting was performed using Kilosort 3.0, followed by manual curation in Phy to exclude noise, multiunit, and unstable clusters.

For simultaneous optogenetic stimulation and electrophysiological recordings, a tapered optical fiber (OptogeniX; 200 µm core diameter, 0.39 numerical aperture, 3-mm active length) was lowered at an angle alongside the Neuropixels probe into the mPFC. Blue light was delivered unilaterally using an LED (Prizmatix, 460 nm) for optotagging (10-, 50-, and 100-ms light pulses) and when paired with odors (2 s).

### Fos induction

Following acquisition of the initial discrimination task and ∼3 days of stable performance, mice underwent a session consisting exclusively of CS+1 and CS+2 (CS+ only) or CS-1 and CS-2 (CS- only) trials. No Task (NT) control mice underwent daily head-fixation in parallel with mice undergoing discrimination training, but were not exposed to the behavioral task. Mice were perfused 3-3.5 h following the session for Fos immunostaining as described below.

### 4-hydroxytamoxifen (4-OHT) preparation

For activity-dependent genetic labeling experiments, 4-OHT (Sigma-Aldrich H6278) was administered via i.p. injection. 4-OHT was initially dissolved in 100% ethanol (20 mg/mL) at 40°C, then mixed with a 1:4 mixture of castor oil and sunflower oil. Ethanol was subsequently evaporated by centrifugation, and the resulting 4-OHT solution was diluted to the desired concentration in the same oil mixture before injection.

### Activity-dependent genetic labeling

To selectively label neurons activated by CS+ or CS- odors, we used FosTRAP2 (TRAP2) mice^38^, in which tamoxifen-inducible Cre recombinase is expressed under the control of the endogenous Fos promoter. Following acquisition of the initial discrimination task and ∼3 days of stable performance, mice underwent a session consisting exclusively of CS+1 and CS+2 (CS+ TRAP) or CS-1 and CS-2 (CS- TRAP) trials (60-80 trials per session, pseudorandomly interleaved). 4-OHT (50 mg/kg) was administered via i.p. injection immediately following the session to induce recombination in Fos-activated neurons. Mice resumed regular discrimination training with all four odor types 24 h later, followed by a second TRAP session and 4-OHT administration the following day.

For random labeling of odor-responsive neurons (RandomTRAP), naïve mice were habituated to head-fixation in the behavioral apparatus for two days. They were then exposed to two neutral odors (anisole, Sigma-Aldrich, 296295; cis-3-hexen-1-ol, Fisher Scientific, AC12077010; both 1% v/v), presented in pseudorandom order for ∼80 trials, followed by 4-OHT administration. This procedure was repeated the following day, after which mice underwent initial discrimination training.

To label neurons recruited during extinction (eCS+1 TRAP), mice first acquired the initial discrimination and subsequently underwent extinction training. When anticipatory responding to eCS+1 declined to approximately 40%, mice were presented exclusively with unrewarded eCS+1 trials (∼60 trials), followed by 4-OHT administration. Mice resumed regular extinction training 24 h later, followed by a second eCS+1 TRAP session and 4-OHT administration the following day.

To assess the efficiency and specificity of activity-dependent labeling, FosTRAP2 mice were crossed with a Cre-dependent H2B-mCherry reporter line (TRAP2;H2B-mCherry). Mice underwent CS+, CS-, or No Task (NT) labeling conditions as described above. During the subsequent 3-4 weeks to allow for reporter expression, mice continued regular discrimination training 1-2 times per week, while NT controls underwent head-fixation without task exposure at the same frequency. Mice were then re-exposed to their respective CS+, CS-, or NT conditions and perfused 3-3.5 h later for Fos immunostaining.

### Optogenetics

Behavioral testing commenced at least three weeks after 4-OHT administration to allow for viral expression. Optical stimulation was delivered bilaterally through implanted tapered optical fibers as described above. ChR2-mediated photoactivation was performed using a 473-nm laser (CrystaLaser; 5–10 mW), delivered as 25-ms pulses at 20 Hz for 2 s beginning at odor onset. For eNpHR3.0-mediated photoinhibition, a 561-nm laser (CrystaLaser; 10–15 mW) was delivered continuously for 5 s beginning at odor onset, with a gradual ramp-down during the final 20% of the illumination period to minimize rebound excitation. Laser power was measured at the fiber tip using a Thorlabs power meter.

Following acquisition of the initial discrimination task, optogenetic manipulations were performed during three behavioral phases: learned discrimination, extinction, and reacquisition. Laser-on and laser-off trials were pseudorandomly interleaved in equal proportions within each behavioral session, with eYFP-expressing mice serving as controls. In a subset of experiments, trials without odor or reward delivery were interleaved with discrimination trials. On these trials, photoactivation was delivered during the 2-s period corresponding to odor presentation, and licking was quantified during the subsequent 3-s trace interval.

For optogenetics during learned discrimination, anticipatory licking was quantified as the mean number of licks during the 3-s delay epoch for each trial type, separately for laser-on and laser-off trials. For each mouse, responses were averaged across the two odors within each CS category (CS+ or CS-). The optogenetic effect was calculated as the within-mouse difference in mean anticipatory lick counts between laser-on and laser-off trials. These differences were compared between ChR2- or eNpHR3.0-expressing mice and their corresponding eYFP controls.

During extinction and reacquisition, anticipatory responding was quantified separately for laser-on and laser-off trials using a trailing window of 50 trials. The number of eCS+1 or CS+1 presentations required to reach extinction (≤20% responding) or reacquisition (≥80% responding) criterion was determined from the first threshold crossing for each stimulation condition. Trials to criterion were compared within mice across stimulation conditions and between experimental and eYFP control groups.

### Histology

Mice were anaesthetized with ketamine (100 mg/kg) and xylazine (10 mg/kg) in PBS via intraperitoneal (i.p.) injection. When fully anaesthetized, the animals were transcardially perfused with 5 mL ice-cold PBS followed by 20 mL of cold 4% PFA in PBS. Brains were dissected and post-fixed for 24-48 h at 4°C in 4% PFA. Coronal sections were cut at 70 μm for verification of viral expression and optic fiber placement, or 50 μm for Fos immunostaining, using a Leica VT1200 vibratome and stored in PBS at 4°C.

For Fos immunostaining, slices were permeabilized for 30 min at RT in PBS containing 0.3% Triton X-100. Slices were blocked for 1 h at RT with PBS containing 0.3% Triton X-100, 2% normal donkey serum and 0.1% fish gelatin. Slices were incubated in primary antibodies (rabbit anti-Fos; Synaptic Systems 226003, 1:2000) diluted in blocking solution at 4°C for 48-72 h. Slices were then washed three times with PBS each for 10 min at RT, incubated for 2 h at RT with secondary antibodies conjugated to Alexa dye (Life Technologies; rabbit Alexa 647 (A31573), 1:250 dilution), and washed three times with PBS. Slices were then mounted in DAPI Fluoromount-G (Southern Biotech) and imaged on a Nikon AZ100 Multizoom microscope.

### Histological quantification

Fluorescence-based cell counts were obtained using custom automated image analysis pipelines developed in NIS-Elements General Analysis 3 (GA3; Nikon). These included quantification of Fos induction, H2B-mCherry reporter expression, eYFP expression and rabies-labeled neurons. Fos induction was expressed as the percentage of DAPI+ cells expressing Fos. TRAP labeling efficiency and specificity were quantified as the percentage of Fos+ and H2B-mCherry+ cells, respectively, that were double-positive for Fos and H2B-mCherry.

### Fluorescence *in situ* hybridization (FISH)

Tissue was fresh-frozen in Tissue-Tek Cryo-OCT compound (Fisher Scientific) on dry ice and stored in -80°C until further use. Tissue was sectioned at a thickness of 15-20 μm and RNAs were detected by RNAscope (Advanced Cell Diagnostics) using the manufacturer’s protocol. The following probes were used: Mm-*Slc17a7* (Cat. #416631), Mm-*Gad2* (Cat. #439371), and Mm-*eYFP*-O4 (Cat. #1268051). All *in situ* hybridizations were imaged using a spinning disk confocal microscope (W1-Yokogawa) and analyzed in ImageJ (Fiji v1.0).

### Anterograde and retrograde tracing

For anterograde tracing, FosTRAP2 mice underwent unilateral viral injections of AAVs encoding Cre-dependent tdTomato followed by CS+ or CS- TRAP labeling as described above. Mice were perfused 3-4 weeks after TRAP labeling for histological analysis.

For monosynaptic retrograde tracing, FosTRAP2 mice underwent unilateral injections of AAVs encoding TVA and rabies glycoprotein followed by CS+ or CS- TRAP labeling as described above. Mice continued regular discrimination training 1-2 times per week for two weeks before undergoing a second stereotaxic surgery for rabies virus injection. Mice were perfused four weeks later for histological analysis.

### Anterograde tracing quantification

Anterograde reporter fluorescence was quantified from microscopy images using ImageJ. Anatomical regions were identified by comparison with a mouse brain atlas using anatomical landmarks, and regions of interest were manually delineated. Corrected total cell fluorescence (CTCF) was calculated as integrated density − (ROI area × mean background fluorescence). Individual CTCF measurements belonging to each anatomical structure were summed, and regional projection fluorescence was expressed as a percentage of the summed CTCF across all quantified regions.

### Neural response quantification

Odor-responsive neurons were identified by comparing spike counts during the 2-s odor presentation with spike counts during the final 2 s of the pre-odor baseline using a Wilcoxon rank-sum test^17^. For each neuron, odor-evoked spike counts were calculated separately for each trial of a given odor, whereas baseline spike counts were pooled across all trial types. Neurons exhibiting significant increases or decreases in firing (p < 0.01) were classified as odor-excited or odor-inhibited, respectively. Baseline-subtracted firing rates were calculated by subtracting the mean firing rate during the 5-s pre-odor period from that during the 2-s odor presentation.

Peristimulus time histograms (PSTHs) were generated from trial-averaged spike counts in 1-ms bins, converted to firing rates, and smoothed with a Gaussian kernel (σ = 250 ms). For visualization, PSTHs were z-scored by subtracting each neuron’s mean baseline firing rate and dividing by its baseline standard deviation, calculated across the 5-s pre-odor period pooled across all trial types.

### CS+ and CS- selectivity

Neuronal selectivity for CS+ versus CS- odors was quantified using the area under the receiver operating characteristic curve (auROC) of trial-wise absolute baseline-subtracted firing rates. The resulting auROC was transformed into a selectivity index (2 x auROC - 1), ranging from -1 (CS- selective) to +1 (CS+ selective). Neurons were classified as CS+ or CS- selective if their selectivity index was ≥ 0.3 or ≤ -0.3, respectively, and they exhibited a significant response to at least one conditioned odor (Wilcoxon rank-sum test, p < 0.01; absolute baseline-subtracted firing rate ≥ 0.5 Hz). The fraction of selective neurons was calculated relative to all recorded neurons before averaging across mice.

For extinction and reacquisition analyses, CS+ and CS- populations were restricted to neurons exhibiting a net excitatory response to their preferred CS category. CS selectivity was determined independently for each recording session using CS+1 and CS+2 during the first extinction and re-extinction sessions, or CS+2 alone during subsequent extinction and reacquisition sessions, in comparison with CS-1 and CS-2. Neurons not assigned to either population were classified as Other neurons.

### Population recruitment and response magnitude

Recruitment was quantified as the fraction of neurons within each population exhibiting a significant excitatory response to CS+1 or eCS+1 (P < 0.01; Δ firing rate ≥0.5 Hz). Response magnitudes were averaged across all neurons within each population, irrespective of their responsiveness to the extinguished or reacquired odor.

For within-session comparisons, all CS+1/eCS+1 trials preceding the change in reinforcement contingency were compared with a trial-matched window late in extinction or reacquisition. All measurements were averaged within each mouse prior to statistical analysis. Within-session comparisons were performed using paired t-tests, and changes across learning stages were assessed using linear mixed-effects models with learning stage as an ordinal fixed effect and mouse identity as a random intercept.

### Trial-by-trial population activity

Baseline-subtracted odor-evoked firing rates were averaged across neurons within each population on individual trials. Population activity and anticipatory responding were aligned to the change in reinforcement contingency, including the final eight presentations preceding the contingency change and subsequent presentations of the extinguished or reacquired odor. Population responses were normalized within each mouse and averaged across mice. Moving-average smoothing was applied for visualization only.

Statistical analyses were performed on unsmoothed responses following the change in reinforcement contingency. Changes in population activity across trials were assessed using linear mixed-effects models, and changes in anticipatory responding were assessed using mixed-effects logistic regression. To assess the relationship between neural activity and behavior, CS+ population activity, CS- population activity and trial number were included as fixed effects in a logistic regression model. Mouse identity was included as a random intercept in all models.

### Principal component analysis and representational distances

Population response vectors were constructed from baseline-subtracted odor-evoked firing rates on individual trials and z-scored for each neuron across trials. Principal component analysis (PCA) was performed independently for each recording session, with responses projected onto the first two principal components for visualization. Representational distances were quantified in the full standardized neuronal population space as the Euclidean distance between trial-type centroids divided by the square root of the number of neurons (RMS Euclidean distance). For comparisons across reinforcement contingencies, distances were additionally calculated using odor representations from the corresponding trial blocks. Distances to CS- odors were averaged across CS-1 and CS-2.

### Support vector machine decoding

Linear support vector machine (SVM) classifiers were trained using LIBLINEAR on population activity in 1-s windows advanced in 250-ms increments. Decoding accuracy was assessed using leave-one-out cross-validation. To examine changes in learned value during extinction and reacquisition, classifiers were trained to distinguish CS+2 from CS-1 and CS-2 and subsequently tested on held-out CS+1/eCS+1 trials. Decoder performance was averaged across 20 subsampling iterations per recording session. Decoding accuracy was compared with chance (50%) using one-sided t-tests, whereas held-out classifications were compared with 50% using two-sided t-tests. Changes across learning stages were assessed using linear mixed-effects models with mouse identity as a random intercept.

### Optotagging and quantification of optogenetic modulation

Neurons exhibiting significant light-evoked responses (p < 0.05) were classified as optotagged. To examine the effects of photoactivation on surrounding neurons, analyses were restricted to non-optotagged neurons. Baseline-subtracted odor responses were averaged across the two odors within each CS category, separately for laser-on and laser-off trials. Neurons exhibiting a mean odor response ≥ 0.5 Hz in the absence of stimulation were included in the modulation analysis. The modulation index was calculated as: R_on_ –R_off_ /|R_on_| + |R_off_|, where R_on_ and R_off_ are the baseline-subtracted odor responses with and without photostimulation, respectively. Modulation indices were averaged across neurons within each session and subsequently across sessions within each mouse. For non-odor-responsive neurons (absolute response magnitude below 0.5 Hz for each of the four odors), the effect of photostimulation was quantified as the difference in baseline-subtracted firing rates between laser-on and laser-off trials, rather than as a normalized modulation index.

### Statistical analysis

All analyses were performed in MATLAB unless otherwise specified. Data are presented as mean ± s.e.m. unless otherwise indicated. For experiments involving multiple recording sessions, measurements were averaged across sessions within each mouse for group-level comparisons. Mixed-effects models accounted for repeated measurements by including mouse identity as a random intercept. Multiple comparisons were corrected using the Benjamini-Hochberg false discovery rate or Holm procedure where indicated. Statistical tests, sample sizes and p-values are specified in the corresponding figure legends.

### Computational model

We extended the Rescorla-Wagner model of associative learning to incorporate two opposing sets of non-negative weights, w₊ and w₋. Each set is a collection of 5 weights one for each of the four odors and a fifth for all odors. A five-component input vector *u* provides, in its first four components, a one-hot representation of which odor was presented. The fifth component of *u* is always 1. The predicted value *v* and reward prediction error *δ* are given by

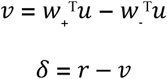

where *r* = 1 for rewarded trials and *r* = 0 otherwise. Weights are updated on each odor presentation according to

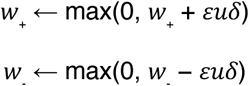

with a common learning rate *ε* = 0.03. Simulations consisted of 2,400 trials (corresponding to ∼600 cue presentations for each odor) with a randomly chosen odor on each trial. Results in Fig. 4q-t were obtained by averaging over 100 full learning sessions.

## References

1 Pavlov, I. P. & Anrep, G. V. Conditioned reflexes; an investigation of the physiological activity of the cerebral cortex. (Oxford University Press, 1927).

2 Dunsmoor, J. E., Niv, Y., Daw, N. & Phelps, E. A. Rethinking Extinction. Neuron 88, 47–63 (2015). 10.1016/j.neuron.2015.09.028

3 Bouton, M. E., Maren, S. & McNally, G. P. Behavioral and Neurobiological Mechanisms of Pavlovian and Instrumental Extinction Learning. Physiol Rev 101, 611–681 (2021). 10.1152/physrev.00016.2020

4 Bouton, M. E. Context and behavioral processes in extinction. Learn Mem 11, 485–494 (2004). 10.1101/lm.78804

5 Weidemann, G. & Kehoe, E. J. Savings in classical conditioning in the rabbit as a function of extended extinction. Learn Behav 31, 49–68 (2003). 10.3758/bf03195970

6 Leung, H. T., Bailey, G. K., Laurent, V. & Westbrook, R. F. Rapid reacquisition of fear to a completely extinguished context is replaced by transient impairment with additional extinction training. J Exp Psychol Anim Behav Process 33, 299–313 (2007). 10.1037/0097-7403.33.3.299

7 Woods, A. M. & Bouton, M. E. Occasional Reinforced Responses During Extinction Can Slow the Rate of Reacquisition of an Operant Response. Learn Motiv 38, 56–74 (2007). 10.1016/j.lmot.2006.07.003

8 Felsenberg, J., Barnstedt, O., Cognigni, P., Lin, S. & Waddell, S. Re-evaluation of learned information in Drosophila. Nature 544, 240–244 (2017). 10.1038/nature21716

9 Felsenberg, J. et al. Integration of Parallel Opposing Memories Underlies Memory Extinction. Cell 175, 709–722 e715 (2018). 10.1016/j.cell.2018.08.021

10 Warren, B. L. et al. Distinct Fos-Expressing Neuronal Ensembles in the Ventromedial Prefrontal Cortex Mediate Food Reward and Extinction Memories. J Neurosci 36, 6691–6703 (2016). 10.1523/JNEUROSCI.0140-16.2016

11 Brebner, L. S. et al. Extinction of cue-evoked food-seeking recruits a GABAergic interneuron ensemble in the dorsal medial prefrontal cortex of mice. Eur J Neurosci 52, 3723–3737 (2020). 10.1111/ejn.14754

12 Villaruel, F. R., Martins, M. & Chaudhri, N. Corticostriatal Suppression of Appetitive Pavlovian Conditioned Responding. J Neurosci 42, 834–849 (2022). 10.1523/JNEUROSCI.1664-21.2021

13 Wang, P. Y. et al. Transient and Persistent Representations of Odor Value in Prefrontal Cortex. Neuron 108, 209–224 e206 (2020). 10.1016/j.neuron.2020.07.033

14 Jun, H. et al. Prefrontal and lateral entorhinal neurons co-dependently learn item-outcome rules. Nature 633, 864–871 (2024). 10.1038/s41586-024-07868-1

15 Ottenheimer, D. J., Hjort, M. M., Bowen, A. J., Steinmetz, N. A. & Stuber, G. D. A stable, distributed code for cue value in mouse cortex during reward learning. Elife 12 (2023). 10.7554/eLife.84604

16 Sosulski, D. L., Bloom, M. L., Cutforth, T., Axel, R. & Datta, S. R. Distinct representations of olfactory information in different cortical centres. Nature 472, 213–216 (2011). 10.1038/nature09868

17 Schoonover, C. E., Ohashi, S. N., Axel, R. & Fink, A. J. P. Representational drift in primary olfactory cortex. Nature (2021). 10.1038/s41586-021-03628-7

18 Schoenbaum, G. & Eichenbaum, H. Information coding in the rodent prefrontal cortex. I. Single-neuron activity in orbitofrontal cortex compared with that in pyriform cortex. J Neurophysiol 74, 733–750 (1995). 10.1152/jn.1995.74.2.733

19 Rudebeck, P. H. & Rich, E. L. Orbitofrontal cortex. Curr Biol 28, R1083–R1088 (2018). 10.1016/j.cub.2018.07.018

20 Namboodiri, V. M. K. et al. Single-cell activity tracking reveals that orbitofrontal neurons acquire and maintain a long-term memory to guide behavioral adaptation. Nat Neurosci 22, 1110–1121 (2019). 10.1038/s41593-019-0408-1

21 Yadav, N. et al. Prefrontal feature representations drive memory recall. Nature 608, 153–160 (2022). 10.1038/s41586-022-04936-2

22 Reinert, S., Hubener, M., Bonhoeffer, T. & Goltstein, P. M. Mouse prefrontal cortex represents learned rules for categorization. Nature 593, 411–417 (2021). 10.1038/s41586-021-03452-z

23 Kim, C. K. et al. Molecular and Circuit-Dynamical Identification of Top-Down Neural Mechanisms for Restraint of Reward Seeking. Cell 170, 1013–1027 e1014 (2017). 10.1016/j.cell.2017.07.020

24 Lui, J. H. et al. Differential encoding in prefrontal cortex projection neuron classes across cognitive tasks. Cell 184, 489–506 e426 (2021). 10.1016/j.cell.2020.11.046

25 Spellman, T., Svei, M., Kaminsky, J., Manzano-Nieves, G. & Liston, C. Prefrontal deep projection neurons enable cognitive flexibility via persistent feedback monitoring. Cell 184, 2750–2766 e2717 (2021). 10.1016/j.cell.2021.03.047

26 Vander Weele, C. M., et al. Dopamine enhances signal-to-noise ratio in cortical-brainstem encoding of aversive stimuli. Nature 563, 397–401 (2018). 10.1038/s41586-018-0682-1

27 Padilla-Coreano, N. et al. Cortical ensembles orchestrate social competition through hypothalamic outputs. Nature 603, 667–671 (2022). 10.1038/s41586-022-04507-5

28 Ahrlund-Richter, S. et al. A whole-brain atlas of monosynaptic input targeting four different cell types in the medial prefrontal cortex of the mouse. Nat Neurosci 22, 657–668 (2019). 10.1038/s41593-019-0354-y

29 Ehret, B. et al. Population-level coding of avoidance learning in medial prefrontal cortex. Nat Neurosci 27, 1805–1815 (2024). 10.1038/s41593-024-01704-5

30 Nieves, G. M., Rahn, R. M., Baskoylu, S. N. & Liston, C. M. Divergent reward cue representations in prefrontal cortex underlie differences in reward motivation between adolescents and adults. bioRxiv (2024). 10.1101/2023.11.07.565069

31 Otis, J. M. et al. Prefrontal cortex output circuits guide reward seeking through divergent cue encoding. Nature 543, 103–107 (2017). 10.1038/nature21376

32 Grewe, B. F. et al. Neural ensemble dynamics underlying a long-term associative memory. Nature 543, 670–675 (2017). 10.1038/nature21682

33 Jun, J. J. et al. Fully integrated silicon probes for high-density recording of neural activity. Nature 551, 232–236 (2017). 10.1038/nature24636

34 Siegle, J. H. et al. Survey of spiking in the mouse visual system reveals functional hierarchy. Nature 592, 86–92 (2021). 10.1038/s41586-020-03171-x

35 Steinmetz, N. A. et al. Neuropixels 2.0: A miniaturized high-density probe for stable, long-term brain recordings. Science 372 (2021). 10.1126/science.abf4588

36 Jeong, H. et al. Mesolimbic dopamine release conveys causal associations. Science 378, eabq6740 (2022). 10.1126/science.abq6740

37 Jeong, H. et al. Memory erasure by dopamine-gated retrospective learning. bioRxiv (2026). 10.64898/2026.01.17.700100

38 Allen, W. E. et al. Thirst-associated preoptic neurons encode an aversive motivational drive. Science 357, 1149–1155 (2017). 10.1126/science.aan6747

39 DeNardo, L. & Luo, L. Genetic strategies to access activated neurons. Curr Opin Neurobiol 45, 121–129 (2017). 10.1016/j.conb.2017.05.014

40 DeNardo, L. A. et al. Temporal evolution of cortical ensembles promoting remote memory retrieval. Nat Neurosci 22, 460–469 (2019). 10.1038/s41593-018-0318-7

41 Yap, E. L. & Greenberg, M. E. Activity-Regulated Transcription: Bridging the Gap between Neural Activity and Behavior. Neuron 100, 330–348 (2018). 10.1016/j.neuron.2018.10.013

42 Ye, L. et al. Wiring and Molecular Features of Prefrontal Ensembles Representing Distinct Experiences. Cell 165, 1776–1788 (2016). 10.1016/j.cell.2016.05.010

43 Kim, H., Ahrlund-Richter, S., Wang, X., Deisseroth, K. & Carlen, M. Prefrontal Parvalbumin Neurons in Control of Attention. Cell 164, 208–218 (2016). 10.1016/j.cell.2015.11.038

44 Hjort, M. M. et al. Prefrontal to ventral tegmental area dynamics drive contingency degradation. Nature 655, 174–182 (2026). 10.1038/s41586-026-10443-5

45 Piantadosi, S. C. et al. Holographic stimulation of opposing amygdala ensembles bidirectionally modulates valence-specific behavior via mutual inhibition. Neuron 112, 593–610 e595 (2024). 10.1016/j.neuron.2023.11.007

46 Gore, F. et al. Neural Representations of Unconditioned Stimuli in Basolateral Amygdala Mediate Innate and Learned Responses. Cell 162, 134–145 (2015). 10.1016/j.cell.2015.06.027

47 Root, C. M., Denny, C. A., Hen, R. & Axel, R. The participation of cortical amygdala in innate, odour-driven behaviour. Nature 515, 269–273 (2014). 10.1038/nature13897

